# Hamilton’s rule for public goods

**DOI:** 10.64898/2026.12.09.772655

**Authors:** Marco Archetti

## Abstract

Hamilton’s rule is exact when the effects of cooperators add up. Public goods rarely do: their benefit is usually a sigmoid or saturating function of the number of producers. The rule can then be kept only by defining *b* and *c* as regression coefficients, which change with relatedness and with the frequency of cooperators, so a rule measured in one population does not predict another. I show that for any group structure in which members are exchangeable, the gradient of selection in a public goods game is 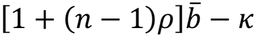, where *κ* is the true cost, *ρ* is relatedness and 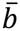 is an average of the marginal benefits with non-negative weights. These weights, multiplied by Hamilton’s factor, are the relatedness coefficients of the general version of Hamilton’s rule. For groups formed by Pólya’s urn, a standard model of relatives that also describes finite populations, the weights are those of Stancu’s generalisation of Bernstein’s operator, with relatedness as its parameter. They increase with relatedness across the whole range from finite populations (*ρ* = −1/(*Z* − 1)) to clonal groups. The regression cost of the classical rule is the true cost minus the cooperator’s own share of the benefit, and is often negative. In simulated experiments, regression *b* and *c* from one population gave the wrong direction of selection in another in 8–18% of cases, against 1–4% for the measured benefit curve. With data digitised from a synthetic bacterial system, fixed-composition experiments predicted the outcome of a separate founder-group experiment more closely than fixed *b* and *c* did, at every founder density.

**Significance:** Hamilton’s rule, *rb* > *c*, is the central principle of social evolution, but most public goods have nonlinear benefits, and then the *b* and *c* measured in one population do not carry over to another. I show that the rule still holds in its classical form, with the true cost and a benefit that is an average of marginal benefits, weighted by coefficients set by population structure. For groups of relatives the weights have a closed form, and one relatedness parameter orders random groups, kin groups and finite populations. Because marginal benefits belong to the organisms, measuring them once predicts selection in other populations. In a synthetic bacterial system, experiments at fixed compositions predict the outcome of a separate experiment.

## Introduction

Hamilton’s rule says that a social trait is favoured when *rb* > *c*: the benefit to others, weighted by relatedness, exceeds the cost to the actor (1). The rule is exact when the fitness effects of individuals add up. Public goods rarely do. The growth of a microbial population that shares an enzyme, a siderophore or a signal usually rises with the fraction of producers along a sigmoid or saturating curve (2, 3, 4). For such traits the rule is kept by defining *b* and *c* as partial regression coefficients of fitness on genotype (5, 6). The rule is then always true, but its terms change with relatedness and with the frequency of cooperators (2, 3, 7). The cost suffers most. As a regression coefficient it is no longer what a cooperator pays: it absorbs part of the cooperator’s own share of the benefit, it can be negative although every cooperator pays (3), and it changes whenever relatedness or frequency changes. It then says little about the trait itself.

Several lines of work have addressed this. Queller added a synergy term to the rule for non-additive pairwise interactions (8) and later further association coefficients for kith and kind, noting that larger groups may need higher-order terms (9). Marshall applied these generalisations to non-additive public goods games with random group size, and found that the regression costs and benefits become too complicated to write in closed form (10). Smith, Van Dyken and Zee (3) generalised Hamilton’s rule by expanding fitness in powers of the frequency of cooperating neighbours, with one higher-order relatedness for each power, and measured the terms in *Myxococcus xanthus*. Their largest terms were of order 10 to 15, because a steep benefit needs high powers. Combining the fitted fitness function with the distribution of group compositions of a separate experimental population, they predicted selection in that population, which showed that a fitness function measured once can predict selection elsewhere. Van Veelen (11) showed that there is a family of correct rules, one for each statistical model of fitness, and that a rule is meaningful when its benefits and cost are constants that do not change with the state of the population. On this view the empirical question is the form of the fitness function, not whether Hamilton’s rule holds (11, 12). Ohtsuki (13) showed that in multiplayer games among relatives, selection depends on associations among three or more group members, not only on pairwise relatedness.

What is missing for public goods is a form of these higher-order terms that stays well behaved for steep benefits and returns the classical rule, a closed form for groups of relatives, and a test of the prediction against constant *b* and *c* across several population structures. Here I give the general rule for *n*-player public goods with an arbitrary benefit, in the basis of marginal benefits. Its relatedness coefficients are non-negative weights that collapse it to the classical rule with an averaged benefit. For groups of relatives formed by Pólya’s urn (14), the weights have a closed form (15): they are those of the operator that Stancu (16) built from the same urn to generalise Bernstein’s polynomials, with relatedness as its parameter. I then test the prediction in simulated experiments and in published data (4).

## Results

### Hamilton’s rule with marginal benefits

In a group of *n* individuals, each member receives *v*(*j*) when the group contains *j* cooperators, and cooperators pay *κ*. Write *Δv*_*k*_ = *v*(*k* + 1) − *v*(*k*) for the marginal benefit of the (*k* + 1)-th cooperator, and *J* for the number of cooperators in a group. Group members are exchangeable, each is a cooperator with probability *x*, and *ρ* is the correlation between the types of two members. The gradient of selection *G* is the difference in expected payoff between a cooperator and a defector; in an infinite population 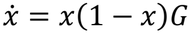.

#### Result 1 (any exchangeable group)

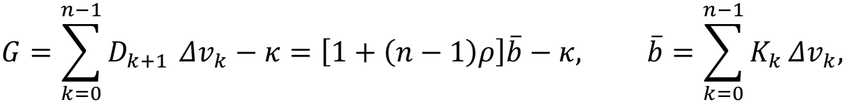

where *D*_*k*+1_ = Cov(*g*, **1**{*J* > *k*})/Var(*g*), *g* is an individual’s own type, and *K*_*k*_ = Cov(**1**{*J* > *k*}, *J*)/Var(*J*). The weights *K*_*k*_ are non-negative and sum to 1, and 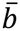 is the least-squares slope of *v*(*J*) on *J* (*SI Appendix*, Proposition 2).

The first form is the general version of Hamilton’s rule (11) for an n-player public good; for public goods with assortment it was given, with weights that sum to Hamilton’s factor, in ref. 15. It has one constant benefit per marginal benefit *Δv*_*k*_, the true cost *κ*, and one relatedness coefficient *D*_*k*+1_ for each. The second form says that these coefficients share a common factor, Hamilton’s factor 1 + (*n* − 1)*ρ*, and that what remains is a set of non-negative weights summing to one. The rule therefore collapses back to its classical form, 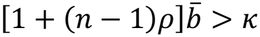, with the true cost and an averaged benefit. With a linear benefit all marginal benefits are equal and the rule is Hamilton’s. With a nonlinear benefit, relatedness changes not only how much the benefit to others counts but also which marginal benefits count (Fig. 1), as Matessi noted (17). The weights are those of a regression slope (18): a marginal benefit counts in proportion to how strongly crossing from *k* to *k* + 1 cooperators covaries with group composition.

**Fig. 1.**
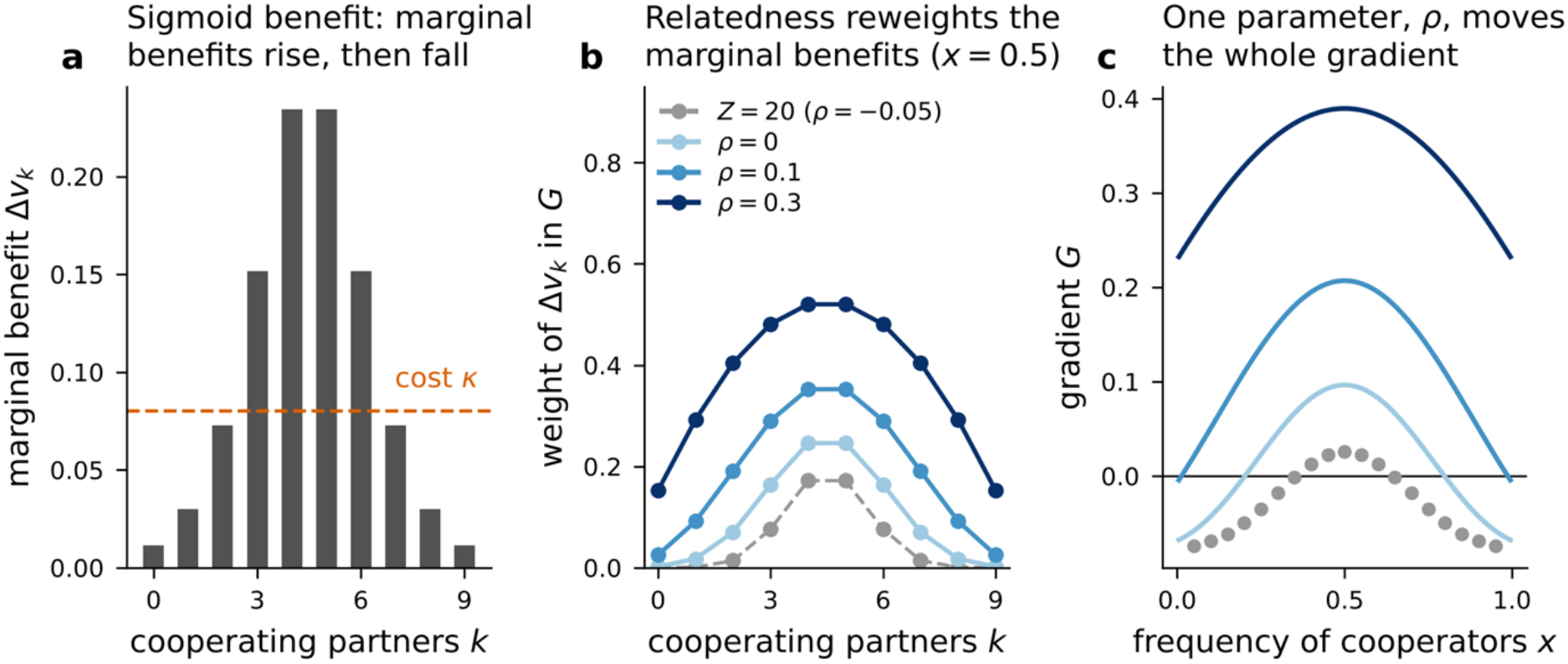
Relatedness sets the weights of the marginal benefits. (**a**) Marginal benefits *Δv*_*k*_ of a sigmoid public good (logistic, steepness 10, threshold 0.5, *n* = 10) and the cost *κ* = 0.08. (**b**) Weight *D* _*k*+1_ of each marginal benefit in the gradient at *x* = 0.5 (Results 1 and 2), in a finite population of *Z* = 20 (*ρ* = −1/19) and in urn groups with *ρ* = 0, 0.1 and 0.3. Every weight rises with *ρ* (Result 3). (**c**) The gradient *G*; cooperators are favoured where *G* > 0. The finite population is shown at its states *J*/*Z*.

### Groups of relatives: Stancu’s weights

In the Eggenberger–Pólya urn, each member drawn is returned with *c* more of its type. With *s* individuals initially, *x* the initial fraction of cooperators and *ρ* = *c*/(*s* + *c*), *c* > 0 gives the beta-binomial groups commonly used for relatives and assortment, *c* = 0 gives random groups, and *c* = −1 gives sampling without replacement from a population of *Z* individuals, with *ρ* = −1/(*Z* − 1).

#### Result 2 (urn groups)

With *N* = *n* − 1,

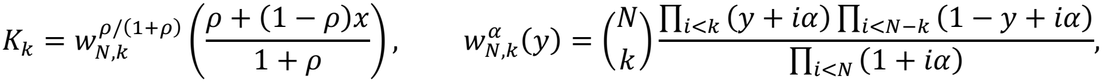

the weights of Stancu’s operator, which reduces to Bernstein’s at *α* = 0 (*SI Appendix*, Theorem 1). For beta-binomial groups (*ρ* > 0) this closed form, and its identity with Stancu’s weights, were given in ref. 15; the urn with removal extends it to finite populations (*ρ* < 0), so that one operator covers random groups, groups of relatives and finite populations.

Two consequences follow. First, 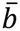 has a closed form for any polynomial benefit. If 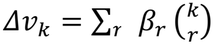, then 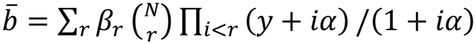, with *y* and *α* as above. These factorial moments are the higher-order associations of Ohtsuki’s framework (13). For urn groups they are those of the Ewens sampling formula with *θ* = (1 − *ρ*)/*ρ* (19, 20), so pairwise relatedness fixes all of them (*SI Appendix*, Proposition 3). Second, random groups, groups of relatives and finite populations are values of one parameter.

#### Result 3 (order in relatedness)

At a fixed frequency, every weight *D*_*k*+1_ is non-decreasing in *ρ*, from finite populations through random groups to clonal groups (*SI Appendix*, Proposition 1). For *ρ* > 0 this was shown in ref. 15; the proof here covers negative and positive relatedness in one argument.

For a benefit that never decreases, more relatedness never reduces selection for cooperators, and the familiar finite-population penalty, the factor (*Z* − *n*)/(*Z* − 1) (21), is Hamilton’s factor at negative relatedness. Because Stancu’s weights form a totally positive kernel for *ρ* ≥ 0, and the hypergeometric weights are totally non-negative for finite populations, the number of interior equilibria is at most the number of sign changes of [1 + (*n* − 1)*ρ*]*Δv*_*k*_ − *κ*, at every relatedness (22, 23) (*SI Appendix*, Lemmas A1 and A2; for *ρ* > 0, ref. 15). A sigmoid benefit gives at most two.

Structures other than the urn, such as groups founded by a few individuals or mixtures of clonal and random groups, have their own weights, given by Result 1. Matching relatedness is exact for linear benefits. For quadratic benefits the first difference from the urn is proportional to the probability that three members share one origin (*SI Appendix*, Proposition 4). Founder groups differ from the urn only at second order in *ρ*, clonal mixtures at first order. The common shortcut of treating partners as independent given the focal individual’s type (24) misses the same term (*SI Appendix*).

### The regression terms in closed form

The usual way to keep Hamilton’s rule regresses fitness on the actor’s type *g* and its partners’ mean type *g*′ (5, 6).

#### Result 4

The regression terms are 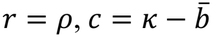 and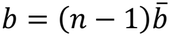. In the multilevel form, the slope of group fitness on the fraction of cooperators is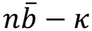, and relatedness is [1 + (*n* − 1)*ρ*]/[(*n* − 1)(1 − *ρ*)] (*SI Appendix*, Theorem 3).

The regression cost is the true cost minus the cooperator’s own share of the averaged benefit. It is negative whenever producing pays for itself, as near the steep part of a sigmoid benefit (Fig. 2a); among 3,000 random sigmoid benefits it was negative in 35% of cases. The regression benefit is the same share delivered to each partner, and changes with both frequency and relatedness (Fig. 2b). In the marginal-benefit form the cost is fixed and all the variation is in the weights (Fig. 2c).

**Fig. 2.**
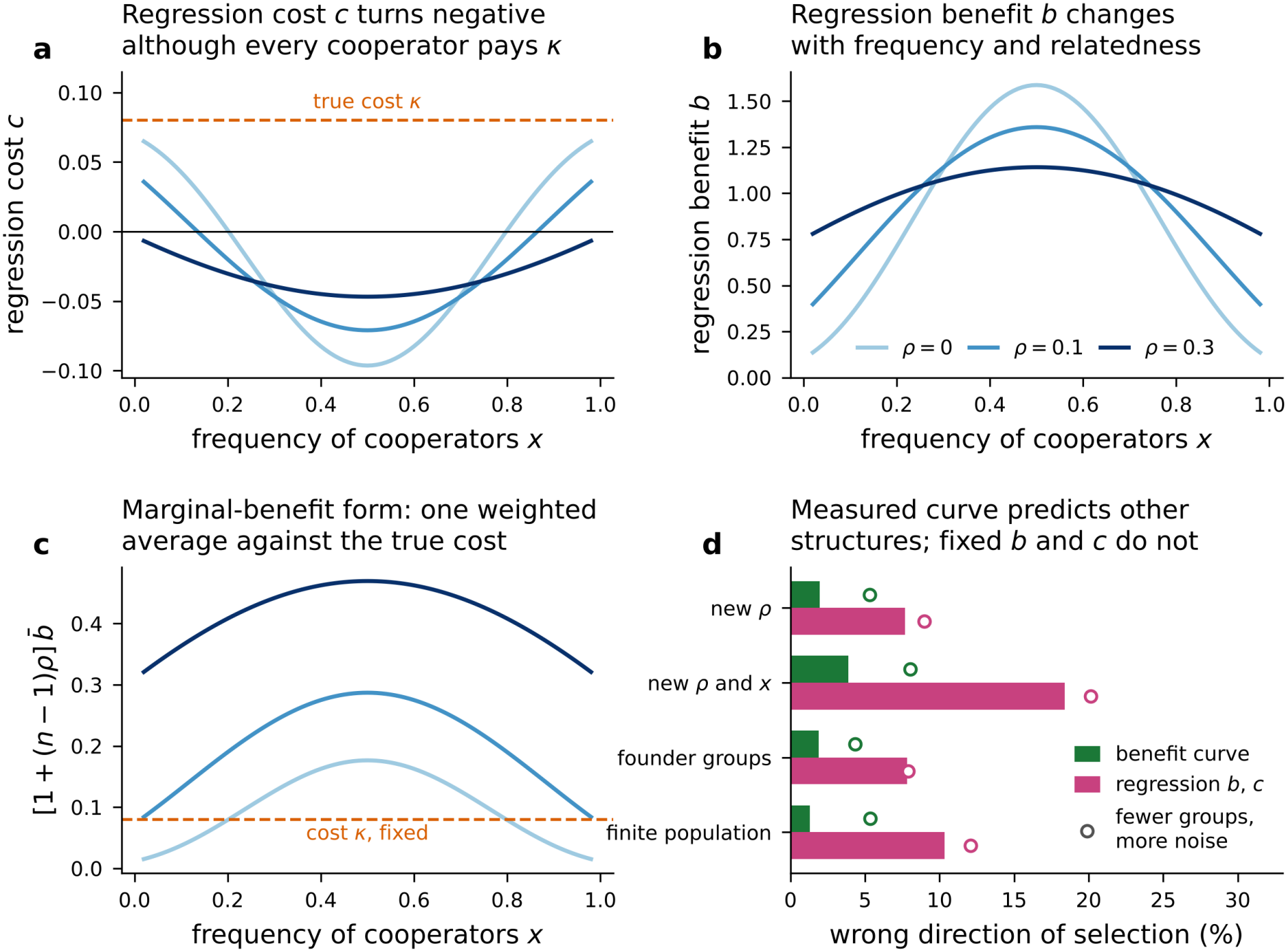
Regression terms and prediction. (**a–c**) Benefit and cost as in Fig. 1, in urn groups with *ρ* = 0, 0.1 and 0.3. (**a**) The regression cost 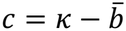 (Result 4) is negative over most frequencies. (**b**) The regression benefit 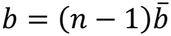 changes with frequency and relatedness. (**c**) In the marginal-benefit form the cost stays *κ*, and all the variation is in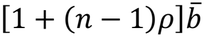. (**d**) Simulated experiments with 3,000 random sigmoid benefits. Measurements of 200 groups of 10 in one urn population (bars; open circles, 50 groups with twice the noise) were used to predict the direction of selection in another population, either from regression *b* and *c* or from the estimated benefit curve. Bars show the percentage of wrong predictions.

### Prediction in simulated experiments

If the marginal benefits are constants, measuring them once should predict selection in any other population, given its weights. I simulated experiments that measure 200 groups of 10 individuals, with noise on individual fitness, in urn groups with random relatedness and frequency, for 3,000 random sigmoid benefits. From each experiment I estimated either the regression *b* and *c* or the benefit curve (the mean benefit at each group composition, and the cost), and predicted the direction of selection in another population: urn groups at a new relatedness, at a new relatedness and frequency, founder groups, or a finite population of 50. The measured curve gave the wrong direction in 1.3–3.9% of cases; regression *b* and *c* in 7.7–18.4% (Fig. 2d). Without measurement noise, regression *b* and *c* still erred in 7.1– 18.2% of cases, so the error is structural, not statistical. With 50 groups and twice the noise, the curve erred in 4.3–8.0% of cases and regression *b* and *c* in 7.9–20.1%.

### A test with data

Chuang, Rivoire and Leibler (4) engineered *Escherichia coli* in which producers make a quorum-sensing signal that lets every cell in the group grow in antibiotic. In one experiment they started subpopulations at 12 fixed producer fractions in 21 trials and measured each subpopulation’s growth and change in producer fraction. In a separate experiment, they founded groups by Poisson dilution of a 50:50 mixture, with a mean of 2.4 to 200 founder cells, measured the distribution of starting compositions, and measured the change in the global producer fraction after the groups were pooled. Their figures are vector graphics, so the plotted values could be recovered from the published file without reading them off an image (228 distinct subpopulations; *Materials and Methods*).

The fixed-fraction experiment gives the curves (Fig. 3a, b). The Poisson experiment gives a new population structure, with its own weights. Combining the two predicts the outcome of the second experiment with nothing fitted to it. The curve-based prediction was closer to the observed change at every founder density (Fig. 3c; root-mean-square error 0.037, against 0.047 for fixed *b* and *c*). The difference is clearest at intermediate density (*λ* = 9.6), where fixed *b* and *c* predicted no change (0.002) but producers increased (observed 0.045; curve 0.021). The reason is visible in Fig. 3b. In this system, producers lose most within the groups that grow most, near equal mixtures; a constant cost puts the largest loss in groups with few producers instead. Both predictions underestimate the increase at the lowest densities, where most groups are pure; groups started from very few cells may differ in ways the fixed-fraction experiment does not capture.

**Fig. 3.**
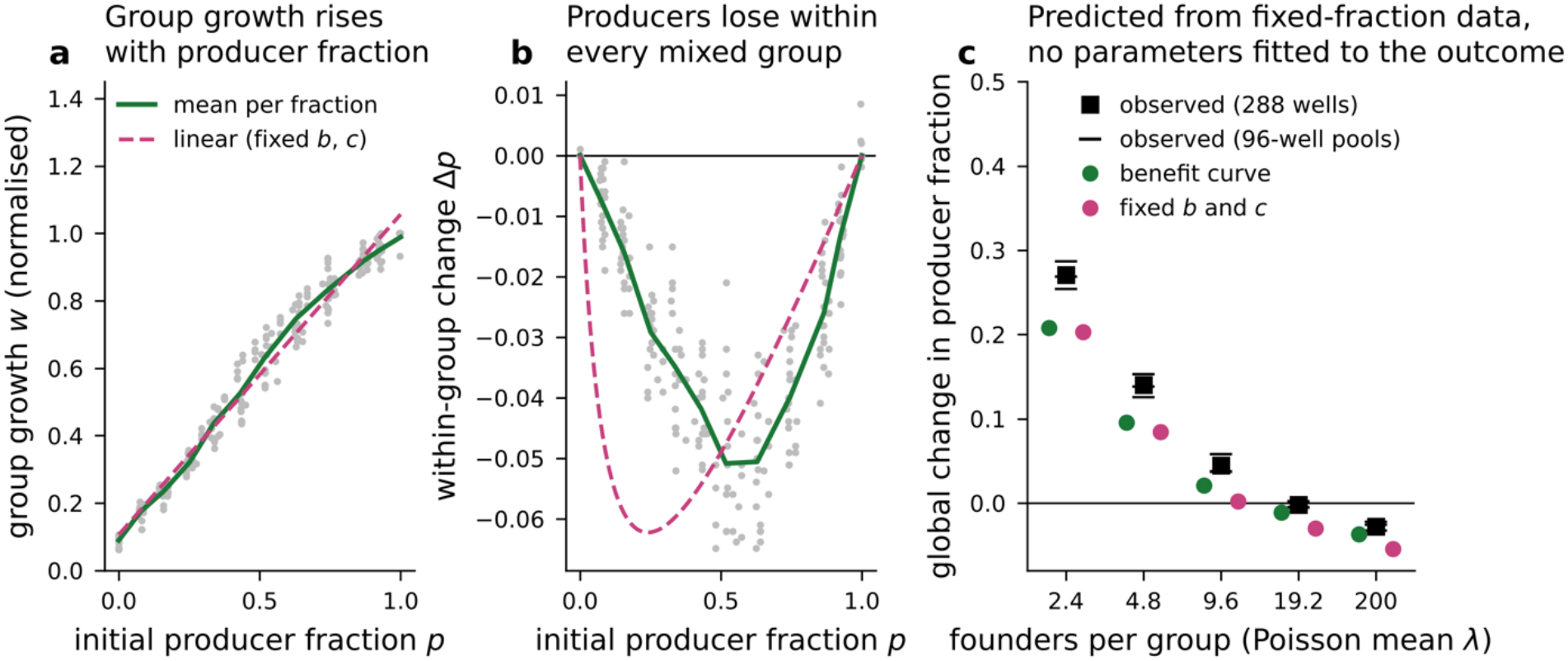
Prediction from data. (**a**) Normalised growth of subpopulations started at 12 fixed producer fractions (grey; 228 subpopulations from 21 trials, recovered from the published figure of ref. 4), with the mean at each fraction (green) and the least-squares line used for fixed *b* and *c* (pink). (**b**) Change in producer fraction within each subpopulation, with the means (green) and the change implied by a constant within-group cost (pink). (**c**) Change in the global producer fraction after groups founded by Poisson dilution (mean *λ* founders) were grown in antibiotic and pooled: observed (black squares, 288 wells; bars, three 96-well pools) and predicted from the fixed-fraction data and the measured distributions of starting compositions, using the benefit curves (green) or fixed *b* and *c* (pink). Intervals are 95% bootstrap intervals over trials. Nothing was fitted to the outcome of the Poisson experiment.

## Discussion

Hamilton’s rule still works for nonlinear public goods, and it does not need regression coefficients to do so. It works in its classical form, with the cost that a cooperator pays and Hamilton’s factor 1 + (*n* − 1)*ρ*. What changes is the benefit: it is an average of the marginal benefits, and the population structure sets its weights as well as multiplying it. With linear benefits the weights do not matter. With sigmoid or saturating benefits, which are the rule rather than the exception in microbial public goods (2, 3, 4), the weights decide the outcome.

For experiments, the result says what to measure. Regression *b* and *c* describe one population at one frequency and cannot be carried to another (Fig. 2d). A benefit curve, the growth of groups against their composition, can: combined with the weights of a given structure, it gives the direction of selection there (Fig. 3). A negative regression cost is not an anomaly; it signals a cooperator that recoups its cost. And an experimental design is itself a set of weights. The regression benefit measured by Chuang et al. (25) is the slope of their growth curve averaged with weights fixed by their ten starting fractions; those weights are zero below 10% and above 95% producers, so the measured benefit says nothing about the response there (*SI Appendix*, Fig. S1). The dependence of the benefit on receptor-gene dosage and on the distribution of compositions that they reported is what the rule, written this way, predicts.

For theory, random groups, groups of relatives and finite populations become one family, ordered by relatedness, and the number of equilibria is bounded across all of them by the same sign rule. How positive assortment changes the outcome for sigmoid benefits is analysed separately (15). Other structures can be compared with this family exactly, through their weights, or approximately, through the association among three members.

The results have limits. The closed form requires groups formed by the urn; other structures need their composition distribution. Island models, in which relatedness arises from limited dispersal and competition is local, are not covered: there relatedness must be scaled for competition among relatives. The test with data is a single system, with data recovered from figures rather than raw measurements, and the curve-based prediction, although closer than fixed *b* and *c*, underestimated the response when groups were founded by very few cells. A test designed for the purpose would measure the benefit curve and at least two population structures in the same experiment.

### How this differs from earlier approaches

Most earlier treatments of nonlinear public goods keep Hamilton’s rule by fitting it to the population of interest (Fig. 4*A*). The regression rule (5, 6) fits *b* and *c* to the fitness of individuals in one population. It always holds there, but its terms change with relatedness and frequency, and the cost absorbs part of the cooperator’s own benefit (Result 4), so the fitted rule does not carry over to another population. Queller’s synergy and association terms (8, 9) add coefficients for non-additive effects, and Marshall (10) found that for non-additive public goods the regression terms have no simple closed form; Result 4 gives them for any benefit.

**Fig. 4.**
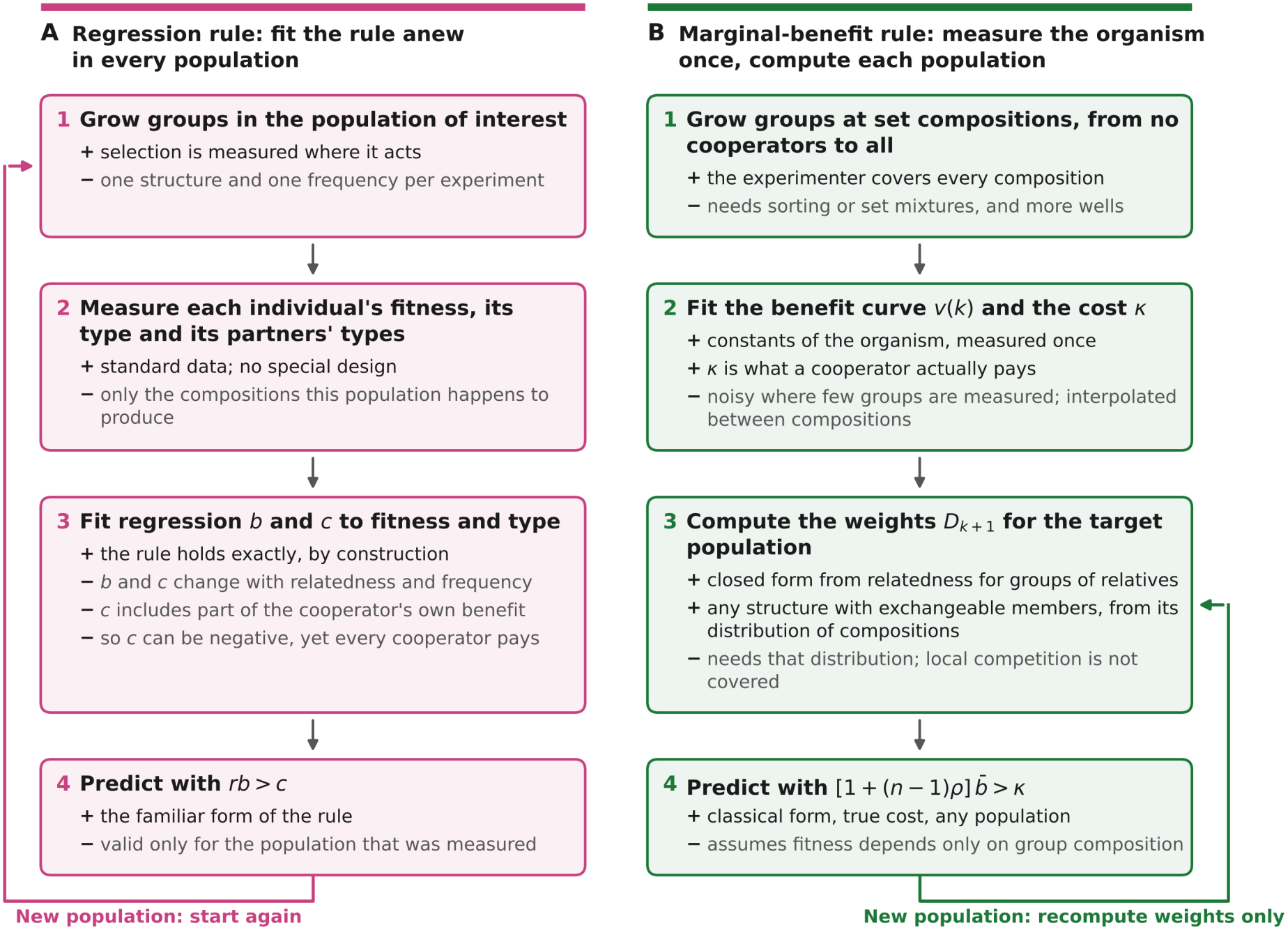
Two ways to use Hamilton’s rule for a public good. (**A**) The regression approach (5, 6, 25) measures selection in the population of interest and fits *b* and *c* to it. The fitted terms hold for that population only, so a new population needs a new experiment. (**B**) The approach of this paper measures the benefit curve and the cost once, at set compositions, and computes the weights of each new population from its structure (Results 1 and 2); for a new population only step 3 is repeated. Each step lists its advantages (+) and limitations (−). Pink, regression approach, and green, this paper, as in Figs. 2d and 3.

Smith, Van Dyken and Zee (3) took the step on which this paper builds. They separated the fitness function from the structure of the population: they expanded fitness in powers of the frequency of cooperating neighbours, measured the coefficients in mixtures of *M. xanthus* strains at set frequencies, computed one higher-order relatedness for each power from the distribution of group compositions, and with these predicted selection in a separate experimental population and in island models. The principle that a fitness function measured once predicts selection in other populations is therefore theirs. Their rule and Result 1 describe the same selection but differ in form. Theirs is a vector rule whose terms reach order 10 to 15 for a steep benefit, and whose cost is the cost of cooperating when all neighbours are noncooperators. Result 1 uses marginal benefits, which are bounded by the range of the benefit and have non-negative weights that sum to one, so the rule returns to its classical form: one relatedness, the cost that a cooperator pays, and an average benefit (Fig. 4*B*). For groups of relatives the weights have a closed form and rise with relatedness (Results 2 and 3), so that random groups, kin groups and finite populations form one family, and the regression terms follow in closed form (Result 4). Their rule also allows the benefit to depend on the recipient’s type, which Result 1, as written, does not. Their test predicted one population; the test here compares the prediction with that of constant *b* and *c* across several founder densities (Fig. 3).

Van Veelen (11) showed that a meaningful rule has constant benefits and a cost, and that the empirical question is the shape of the fitness function. For public goods these constants are the marginal benefits and the cost, and Result 1 gives their relatedness coefficients, which the general framework leaves to be specified. Ohtsuki (13) showed that associations among three or more group members matter; for urn groups they follow from relatedness through the Ewens formula. Peña et al. (26) showed that under weak selection relatedness multiplies a binomial average of the payoffs; here it also changes the weights.

Chuang, Rivoire and Leibler (4, 25) measured the ingredients of this approach without combining them. They measured growth at fixed producer fractions, which is a benefit curve, and showed separately that in groups founded by a few cells the global fraction of producers rose although it fell within every group. They then described their system with a multilevel model with constant *b* and *c* (25). The curve was not used to predict the founder experiment; Fig. 3 does this, and the curve predicts it more closely than constant *b* and *c*.

Earlier work, in short, showed that Hamilton’s rule needs further terms when benefits are nonlinear, and Smith et al. showed that such terms, with a fitness function measured once, can predict selection. The result here returns those terms to the classical rule, with the true cost and one relatedness, and gives them in closed form for groups of relatives, where a benefit curve measured once predicts selection at any relatedness through a single parameter.

## Materials and Methods

### Model and proofs

The model, the full statements of Results 1–4 and all proofs are in *SI Appendix*. The proof of Result 2 uses exchangeability and a telescoping identity for the urn law; Result 3 follows from a product form of the weights that holds for every urn, with negative or positive relatedness, and a counting argument; the bound on equilibria uses two total-positivity lemmas proved in *SI Appendix*. All closed forms were checked numerically, with largest errors below 10^−12^ (*SI Appendix*, Table S1).

### Simulated experiments

Benefits were logistic, *v*(*j*) = [*ℓ*(*j*/*n*) − *ℓ*(0)]/[*ℓ*(1) − *ℓ*(0)] with *ℓ*(*u*) = 1/(1 + *e*^−*s*(*u*−*h*)^), steepness *s* uniform in 3–30, threshold *h* in 0.1–0.9, cost *κ* in 0.005– 0.3, and *n* = 10. Each experiment drew 200 groups (or 50) from urn groups with relatedness uniform in 0–0.5 and frequency in 0.1–0.9. Individual fitness was *v*(*J*) − *κg* plus Gaussian noise with standard deviation 0.1 (or 0.2). Regression *b* and *c* were estimated by least squares of fitness on *g* and on the partners’ mean type. The benefit curve was estimated by least squares of fitness on one indicator per observed group composition and on *g*, which gives *v*(*j*) and *κ*; unobserved compositions were interpolated linearly and held constant beyond the observed range. Predictions used Result 1 with the weights of the target structure: urn groups at a new relatedness (0–0.5) and the same or a new frequency, founder groups with 2–10 founders, and a population of 50 with the nearest number of cooperators. The regression prediction was *rb* − *c* with *r* the target’s relatedness.

### Data

Data were extracted from the vector graphics of the published PDF of Chuang et al. (4) with pdfplumber, by reading the coordinates of plotted markers and calibrating them against the axis ticks. From their Fig. 2A, each subpopulation’s initial producer fraction and normalised growth were read from the top panel, and its change in producer fraction from the bottom panel, matched by trial colour and position; the two panels’ values agreed to within 0.006. Overlapping identical markers cannot be separated, so 228 of the 252 subpopulations were recovered. From their Fig. 3A, I read the change in global producer fraction for the 288-well pool and the three 96-well pools at each Poisson mean, and the histograms of initial producer fractions (20 bins). Both experiments used the same strains, antibiotic concentration (6.25 µg/ml chloramphenicol), dilution and duration (4).

### Prediction from data

The curve-based prediction interpolated linearly between the mean growth *w*(*p*) and mean change *Δp*(*p*) at each of the 12 fractions, with no change in pure groups, and computed the global change as E[*w*(*p*)(*p* + *Δp*(*p*))]/E[*w*(*p*)] − E[*p*] over the measured histogram, with groups of equal initial size and the end bins taken as pure groups. The fixed-*b*-and-*c* prediction used the multilevel linear model of Chuang et al. (25): growth *a* + *bp*, fitted by least squares, and a constant within-group cost *c*, fitted to *w Δp* = −*c p*(1 − *p*). Intervals are the 2.5th and 97.5th percentiles over 500 bootstrap resamples of the 21 trials. Using bin centres instead of pure end bins changed the predictions by less than 0.02 and did not change their order.

## Data and code availability

The digitised data, simulation output and code are provided as Dataset S1.

## Funding

None.

## Competing interests

None.

## Supporting Information

This appendix gives the model, the full statements and proofs of the results in the main text, further results on other group structures, the regression terms in closed form, and the numerical checks. Results 1, 2, 3 and 4 of the main text are Proposition 2, Theorem 1, Proposition 1 and Theorem 3 here.

### S1. Model

#### Groups

A group of *n* individuals is drawn from an urn that holds *a* individuals of type A (cooperators) and *b* of type B (defectors), with *s* = *a* + *b*. After each draw the individual is returned together with *c* more of the same type. Write *N* = *n* − 1 for the number of a focal individual’s partners and

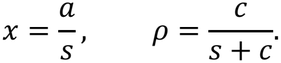

Group members are exchangeable. Each is a cooperator with probability *x*, and *ρ* is the correlation between the types of two members, their relatedness.

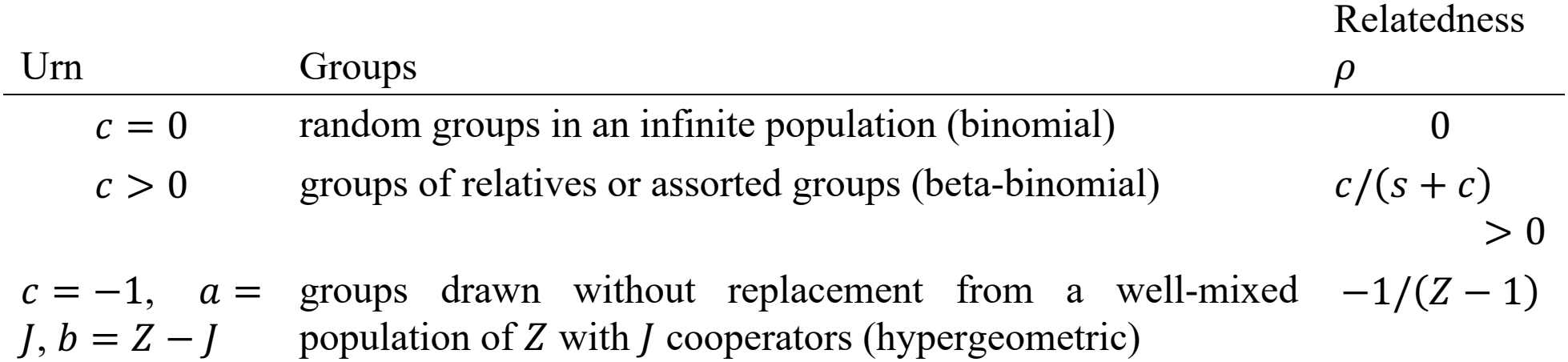

| Urn | Groups | Relatedness *ρ* |
|---|---|---|
| *c* = 0 | random groups in an infinite population (binomial) | 0 |
| *c* > 0 | groups of relatives or assorted groups (beta-binomial) | *c*/(*s* + *c*) > 0 |
| *c* = −1, *a* = *J*, *b* = *Z* − *J* | groups drawn without replacement from a well-mixed population of *Z* with *J* cooperators (hypergeometric) | −1/(*Z* − 1) |

#### Payoffs

In a public goods game every member of a group with *j* cooperators receives *v*(*j*), and cooperators pay *κ*. Write *Δv*_*k*_ = *v*(*k* + 1) − *v*(*k*) for the marginal benefit of the (*k* + 1)-th cooperator. More generally, in any two-strategy game a cooperator with *k* cooperating partners receives *a*_*k*_ and a defector receives *b*_*k*_; in the public goods game *a*_*k*_ = *v*(*k* + 1) − *κ* and *b*_*k*_ = *v*(*k*).

#### Gradient

Let *K*_*A*_ and *K*_*B*_ be the numbers of cooperating partners of a focal cooperator and a focal defector. The gradient of selection is 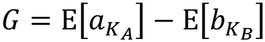. In an infinite population the replicator dynamics are 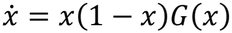; in a finite population, *G* at *J* cooperators gives the direction of selection at that state.

#### Stancu’s operator

For a sequence *f*_0_, …, *f*_*d*_, a parameter *α* and a point *y*,

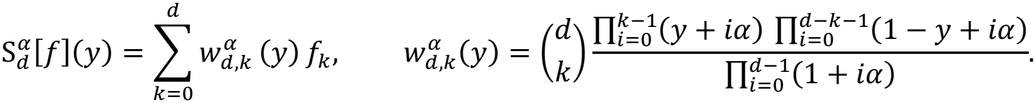

With *α* = 0 it is Bernstein’s operator. Its weights are the probabilities of the urn with *y*/*α* balls of one type and (1 − *y*)/*α* of the other, one ball added per draw.

### S2. Hamilton’s rule in Stancu form

#### Theorem 1 (public goods).

For groups formed by the urn,

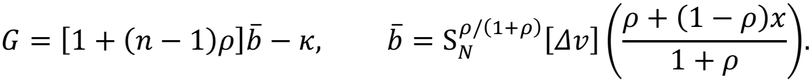

*What it means*. Cooperators are favoured when

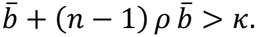

This is Hamilton’s rule. A cooperator raises the benefit of every member of its group, itself included, by 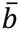 on average. It pays *κ*. Its *n* − 1 partners are related to it by *ρ*. What is not standard is 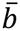: an average of the marginal benefits *Δv*_0_, …, *Δv*_*n*−1_ whose weights depend on *ρ* and *x*. The weights are those of Stancu’s operator, with parameter *ρ*/(1 + *ρ*) and evaluated at (*ρ* + (1 − *ρ*)*x*)/(1 + *ρ*). With a linear benefit all marginal benefits are equal, 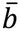 is that common value, and the rule is Hamilton’s. With a nonlinear benefit, relatedness changes not only the weight given to others but also which marginal benefits count, as Matessi (1988) observed. Theorem 1 makes this exact (main text, Fig. 1). For beta-binomial groups (*ρ* > 0) the same closed form was given by Archetti (2026), who also identified its weights as Stancu’s; the urn with removal extends it to finite populations (*ρ* < 0). (Appendix A.2.)

#### Theorem 2 (any two-strategy game).

For groups formed by the urn,

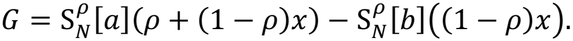

#### What it means

A cooperator meets partners as if the frequency of cooperators were *ρ* + (1 − *ρ*)*x*, a defector as if it were (1 − *ρ*)*x*, and in both cases group composition is spread according to Stancu’s operator with parameter *ρ*. The shifted frequencies are the familiar rule that a partner shares the focal individual’s type with probability *ρ*. They are not enough: averaging the payoffs binomially at those frequencies (McElreath & Boyd 2007, p. 162) assumes that partners are independent given the focal individual’s type, which ignores associations among three or more members (Ohtsuki 2014). The Stancu weights include them exactly; Section S4 gives the size of the error. (Appendix A.1.)

### S3. Using the rule

#### Closed forms for polynomial benefits

Expand the marginal benefits in the binomial basis,

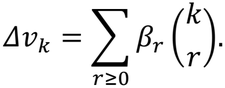

Here *β*_0_ is the marginal benefit of the first cooperator, *β*_1_ the change in marginal benefit with each additional cooperator (synergy, or diminishing returns if negative), and so on. Stancu’s operator has the factorial moments 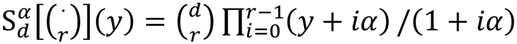. Hence

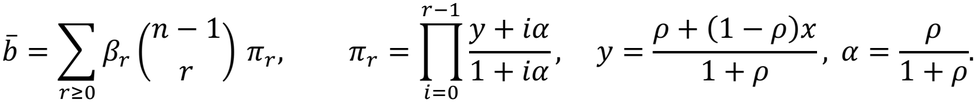

Each *π*_*r*_ is the probability that *r* given partners are all cooperators, in the urn as it stands after one cooperator and one defector have been drawn. These are the higher-order associations of Ohtsuki (2014). In urn groups they are all fixed by the pairwise relatedness *ρ* and the frequency *x*, so pairwise relatedness is enough.

- **Linear benefit** (*β*_*r*_ = 0 for *r* ≥ 1): [1 + (*n* − 1)*ρ*]*β*_0_ > *κ*.
- **Quadratic benefit** (constant synergy *β*_1_):

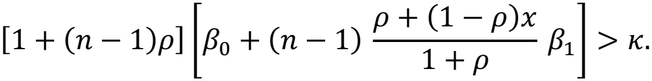

In pairs (*n* = 2) the synergy term reduces to [*ρ* + (1 − *ρ*)*x*]*β*_1_, weighted by the probability that the partner of a cooperator is a cooperator, as in two-player analyses of synergy (Queller 1985).

#### Finite populations are negative relatedness

With *ρ* = −1/(*Z* − 1) and *x* = *J*/*Z*, Hamilton’s factor is (*Z* − *n*)/(*Z* − 1), and Theorem 1 is the exact gradient in a well-mixed population of *Z*: one hypergeometric average of the marginal benefits, with the cost inflated by (*Z* − 1)/(*Z* − *n*). For a linear benefit this is the condition *β*_0_(*Z* − *n*)/(*Z* − 1) > *κ* (Pacheco et al. 2009). The familiar spite of finite populations is Hamilton’s rule at negative relatedness.

#### Invasion

In a finite population, a single cooperator (*J* = 1) is evaluated at *y* = 0, where all weight falls on the first marginal benefit: it is favoured if and only if *Δv*_0_(*Z* − *n*)/(*Z* − 1) > *κ*. Under positive relatedness, a rare cooperator (*x* → 0) is evaluated at *y* = *ρ*/(1 + *ρ*), so its fate depends on an average of all the marginal benefits, weighted towards the first ones.

#### Number of rest points

Because the weights sum to 1, 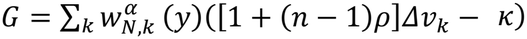, and the evaluation point *y* increases with *x*. For *ρ* ≥ 0, Stancu’s weights are a beta mixture of binomial weights, and the kernel is totally positive (Lemma A1). For *ρ* = −1/(*Z* − 1), the weights at the population states are hypergeometric, and that kernel is totally non-negative (Lemma A2). Both properties make averaging unable to create sign changes (Karlin 1968). So for every *ρ*, the number of interior rest points is at most the number of sign changes of the sequence

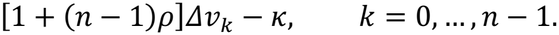

An S-shaped benefit, whose marginal benefits rise and then fall, gives at most two interior rest points at every level of relatedness.

#### Order in relatedness

Write 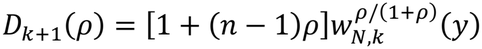 for the weight of *Δv*_*k*_ in Theorem 1, so that *G* = ∑_*k*_ *D* _*k+*1_ *Δv*_*k*_ − *κ*.

##### Proposition 1 (monotonicity in relatedness).

At a fixed frequency *x*, every weight *D* _*k*+1_ is non-decreasing in *ρ* over the whole range: along finite populations (*ρ* = −1/(*Z* − 1), *x* = *J*/*Z*, with *Z* increasing), up to random groups (*ρ* = 0), and through beta-binomial groups (*ρ* > 0). In particular the weights of a finite population lie below the binomial weights at the same frequency, and tend to them as *Z* → ∞.

##### What it means

When the benefit never decreases with the number of cooperators, more relatedness never reduces selection for cooperators, and the finite-population penalty is the negative end of the same order (main text, Fig. 1b, c). For *ρ* > 0 the result was shown by Archetti (2026), with the same counting argument. One argument covers the whole range: every urn gives the weights the same product form in *u* = *c*/*s*, which is negative for finite populations and positive for relatives, and each weight is non-decreasing in *u*. (Appendix A.5.)

#### Clonal groups

As *ρ* → 1, Theorem 1 tends to *v*(*n*) − *v*(0) − *κ*, the gradient in clonal groups.

### S4. Other group structures

The urn is one model of how relatives come together. Groups founded by a few individuals, groups of siblings, and populations in which some groups are clonal and others random are different models, with different associations among three or more members. This section gives the exact form of Hamilton’s rule for any of them, places the urn within Ohtsuki’s (2014) framework, and measures how well the urn approximates the others.

#### Proposition 2 (any exchangeable group).

Let the types of group members be exchangeable, with frequency *x* and pairwise relatedness *ρ* < 1, and let *J* be the number of cooperators in a group. Then

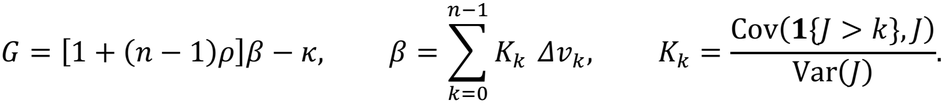

The weights *K*_*k*_ are non-negative and sum to 1, and *β* is the least-squares slope of *v*(*J*) on *J*. For urn groups, *K*_*k*_ is the Stancu weight of Theorem 1.

*What it means*. Hamilton’s factor 1 + (*n* − 1)*ρ* and the cost are the same for every group structure with relatedness *ρ*. Structures differ only in how they weight the marginal benefits, and the weights are those of a regression slope (Yitzhaki 1996): *Δv*_*k*_ counts in proportion to how strongly crossing from *k* to *k* + 1 cooperators covaries with group composition. The urn is the one-parameter family in which these weights are fixed by *ρ* alone. (Appendix A.4.)

#### Proposition 3 (Ohtsuki’s associations).

In urn groups, the probability that *ℓ* group members trace back to *m* distinct origins is given by the Ewens (1972) formula,

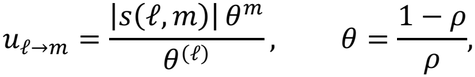

with *s*(*ℓ, m*) the Stirling numbers of the first kind and *θ*^(*ℓ*)^ = *θ*(*θ* + 1) … (*θ* + *ℓ* − 1). The probability that *ℓ* members are all cooperators is then 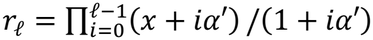 with *α*′ = *ρ*/(1 − *ρ*), a Stancu moment, and Ohtsuki’s (2014) expression for the change in frequency (his equation 2.4) evaluates to *x*(1 − *x*) *G*, with *G* as in Theorem 2.

#### What it means

In the urn, each new member either copies an earlier member, with probability proportional to the number already drawn, or is a fresh draw from the population. This is Hoppe’s (1984) urn, whose genealogy is Ewens’. Ohtsuki’s framework needs all the associations *u*_*ℓ*→*m*_; the urn supplies them from *ρ*, and Theorem 2 sums his double series in closed form. The triplet association, the probability that three members share one origin, is *u*_3→1_ = 2*ρ*^2^/(1 + *ρ*). Groups of full siblings, with *ρ* = 1/2 and *u*_3→1_ = 1/4 in Ohtsuki’s example, are not urn groups, for which *u*_3→1_ would be 1/3. (Appendix A.6.)

##### Proposition 4 (the urn as an approximation).

Consider any structure in which group members trace back to independent origins, as in Ohtsuki (2014), with pairwise relatedness *ρ* and triplet association *P*_3_. For a quadratic benefit, *Δv*_*k*_ = *β*_0_ + *β*_1_*k*,

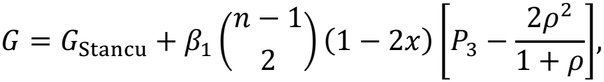

where *G*_stancu_ is Theorem 1 at the same *ρ*.

*What it means*. Matching relatedness is exact for a linear benefit, whatever the structure. The first error appears with synergy or discounting (*β*_1_ ≠ 0), is proportional to the difference in triplet association, and vanishes at *x* = 1/2. Two cases bracket the urn:

- **Founder groups**, in which each member descends from one of *f* founders drawn at random: *ρ* = 1/*f* and *P*_3_ = *ρ*^2^. The error is 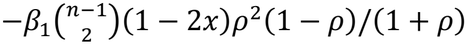, of second order in *ρ*. Full siblings in a haploid population are founder groups with *f* = 2.
- **Clonal mixtures**, in which a fraction *ρ* of groups are clonal and the rest are random: *P*_3_ = *ρ*, and the error is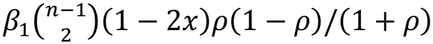, of first order.

The urn lies between them, since *ρ*^2^ ≤ 2*ρ*^2^/(1 + *ρ*) ≤ *ρ*. For sigmoid benefits I compared each structure with the urn at the same *ρ* (300 random cases each; *n* = 10 or 20; steepness 3 to 30, threshold 0.1 to 0.9, cost 0.005 to 0.3; 100 frequencies per case). The direction of selection differed at 2.7% of the frequencies for founder groups (*f* = 2, …,10) and at 11.0% for clonal mixtures (*ρ* from 0.02 to 0.5). The number of rest points differed in 52 and 137 of the 300 cases. The urn is therefore a fair approximation for founder groups and a poor one for clonal mixtures, and Proposition 2 gives the exact answer for both. (Appendix A.6.)

##### The independent-partner shortcut

Averaging the payoffs binomially at the shifted frequencies *y*_*A*_ = *ρ* + (1 − *ρ*)*x* and *y*_*B*_ = (1 − *ρ*)*x* (McElreath & Boyd 2007) is exact for payoffs linear in the number of cooperating partners. For quadratic payoffs, 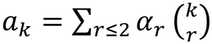 and 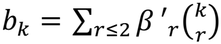, it misses

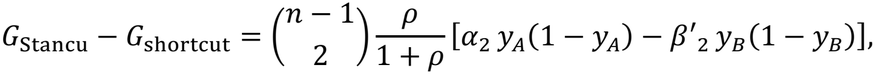

which in the public goods game with 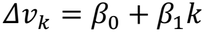 is 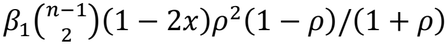, the same as for founder groups. For sigmoid benefits, with *ρ* from 0.02 to 0.5 and the same ranges as above, the shortcut gave the wrong direction of selection at 8.6% of the frequencies and the wrong number of rest points in 64 of 300 cases.

### S5. The regression terms and the experiment of Chuang et al. (2010)

#### The standard approach

With nonlinear benefits, Hamilton’s rule is usually kept in its regression form (Queller 1992; Gardner et al. 2011). Individual fitness *w* is regressed on the actor’s own type *g* (1 for a cooperator, 0 for a defector) and on the mean type *g*′ of its partners. The two partial regression coefficients are −*c* and *b*, and *r* is the regression of *g*′ on *g*. The rule *rb* > *c* then holds exactly, by construction. It is the form most often used with microbial data; Smith et al. (2010) instead generalised the rule with higher-order relatedness moments. Its price is that *b* and *c* are no longer properties of the behaviour. They must be estimated anew for each population structure and frequency, the “cost” can be negative although every cooperator pays, and the rule cannot say what happens when relatedness changes (Allen et al. 2013). The multilevel form, in which group fitness is regressed on group composition, has the same limitation. Chuang, Rivoire & Leibler (2010) used it in a synthetic microbial system with a public good. They found that the measured benefit depended both on the dosage of the signal receptor gene and on the distribution of initial producer fractions, and concluded that, with a nonlinear growth response, knowing *b* and *c* does not tell what happens when either the population structure or the biochemistry changes.

#### Theorem 3 (the regression terms in closed form)

For groups formed by the urn,

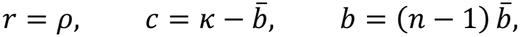

with 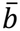 the Stancu average of Theorem 1, which is also the least-squares slope of the benefit against the number *J* of cooperators in a group (Proposition 2). For other group structures the same holds with *β* of Proposition 2 in place of 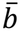. In the multilevel form, the regression of group fitness on the fraction of cooperators is 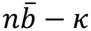, the within-group cost is *κ*, and relatedness is [1 + (*n* − 1)*ρ*]/ [(*n* − 1)(1 − *ρ*)]. (Appendix A.4.)

#### What it means

The regression cost is the real cost minus the cooperator’s own share of the averaged marginal benefit. It is negative exactly when that share exceeds the cost, that is, when producing pays for itself, as it does near the threshold of a sigmoid benefit. The regression benefit is the same averaged marginal benefit, delivered to each of the *n* − 1 partners. Both depend on population structure and frequency, but only through the Stancu weights given to the marginal benefits *Δv*_*k*_, which are set by the biology of the good.

#### Side by side

Take groups of *n* = 10, a logistic benefit *v*(*j*) = [*ℓ*(*j*/*n*) − *ℓ*(0)]/[*ℓ*(1) − *ℓ*(0)] with *ℓ*(*u*) = 1/(1 + *e*^− 10(*u*−0.5)^), and cost *κ* = 0.08.

| Relatedness *ρ* | Frequency *x* | Regression cost *c* | Regression benefit *b* | Stancu cost *κ* | Stancu share *b̄* | Gradient *G* |
|---|---|---|---|---|---|---|
| 0 | 0.2 | 0.001 | 0.711 | 0.08 | 0.079 | −0.001 |
| 0 | 0.5 | −0.096 | 1.588 | 0.08 | 0.176 | 0.096 |
| 0.1 | 0.2 | −0.020 | 0.899 | 0.08 | 0.100 | 0.110 |
| 0.1 | 0.5 | −0.071 | 1.359 | 0.08 | 0.151 | 0.207 |
| 0.3 | 0.2 | −0.030 | 0.993 | 0.08 | 0.110 | 0.328 |
| 0.3 | 0.5 | −0.047 | 1.142 | 0.08 | 0.127 | 0.389 |

In the regression form (main text, Fig. 2a, b), the cost is negative in five of the six cases, although every cooperator pays 0.08, and the benefit ranges from 0.71 to 1.59. Nothing in the regression says why. The Stancu form keeps the cost at 0.08 and puts all the variation in one quantity, 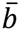, the average marginal benefit of a cooperator, with explicit weights. At *ρ* = 0 and *x* = 0.5, for example, that share (0.176) exceeds the cost. A cooperator there is often pivotal, so producing pays for itself, and this is why the regression cost is negative.

#### Prediction

The practical difference is prediction. In standard use, *b* and *c* measured in one population are used to ask whether cooperation would be favoured at another relatedness. I drew 4,000 random logistic benefits (steepness 3 to 30, threshold 0.1 to 0.9, cost 0.005 to 0.3, frequency 0.05 to 0.95, *n* = 10). Estimating *b* and *c* at one relatedness between 0 and 0.5 and applying *rb* > *c* at another gave the wrong direction of selection in 306 cases (7.7%). The multilevel form, with *b* held fixed and *r* updated, gave the same 306 errors. Theorem 1 gives the exact answer from the benefit curve and *ρ*: the curve is measured once, and the effect of any change in relatedness or frequency follows from it.

#### The experiment of Chuang et al

In their system, producers make a signal that lets every cell in the group grow faster in antibiotic. Groups were started at ten fixed producer fractions, from 10% to 95%, grown in antibiotic, and pooled. Their Hamilton’s rule is the multilevel form: *r* = Var(*p*)/E[*p*(1 − *p*)], which is 0.46 for their set of fractions; *b* is the regression of group growth on the producer fraction *p*; and *c* is the growth disadvantage of producers within a group. Lowering arginine for arginine-dependent producers raised *c* and lowered *b* a little. Extra copies of the receptor gene *rhlR* made the signal more effective, yet lowered *b*, because growth became nonlinear in *p*.

Their groups contained many cells, so the producer fraction is effectively continuous. Write *ϕ*(*p*) for the growth of a group without the cost. The continuous form of Proposition 2 is

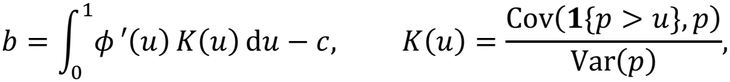

with *K* ≥ 0 and 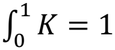 (Yitzhaki 1996). The benefit is a weighted average of the slope of the growth curve. The slope belongs to the cells: it is what *rhlR* dosage and arginine change. The weights belong to the design: for their ten fractions, *K* is zero below 0.1 and above 0.95 and largest, at 1.57, between 0.5 and 0.6. A change that raises growth at every composition can therefore lower *b*, if it flattens the curve where the weights are large, which is the case drawn in their Figure 3A and in Fig. S1 here. The two dependences that Chuang et al. found entangled are the two factors of one integral.

For groups formed by the urn, the producer fraction of a large group has a beta distribution with parameters *xθ* and (1 − *x*)*θ*, with *θ* = (1 − *ρ*)/*ρ* as in Proposition 3, and *K* is the beta density with parameters *xθ* + 1 and (1 − *x*)*θ* + 1: the continuous counterpart of Stancu’s weights. For fractions spread uniformly on [0,1] (*x* = 1/2, *ρ* = 1/3) it is 6*u*(1 − *u*). This points to a reanalysis that I do not attempt here: the growth curves they report at each *rhlR* dosage contain what is needed to compute *b* for other sets of initial fractions, including the founder groups made by Poisson dilution in their earlier study (Chuang et al. 2009).

**Fig. S1.**
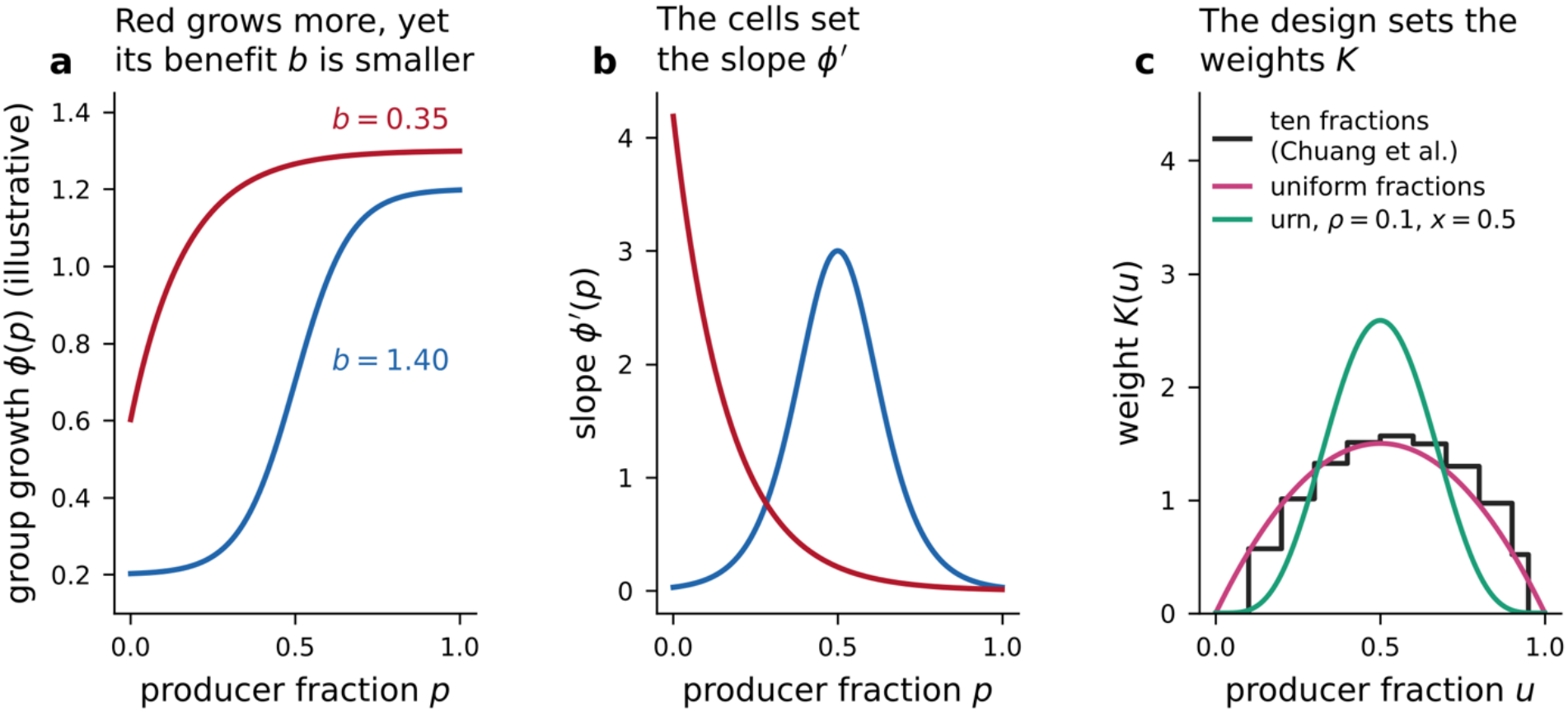
The measured benefit is the slope of the growth curve averaged with weights set by the design. (a) Two hypothetical growth curves of a group against its producer fraction (illustrative, not data; cost omitted). Red grows more than blue at every fraction, yet with the ten initial fractions of Chuang et al. (2010) its least-squares slope is 0.35, against 1.40 for blue, the situation of their Figure 3A. (b) The slopes *ϕ*^’^, set by the organisms. (c) The weights 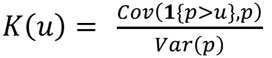 for the ten fractions of Chuang et al. (10%, 20%, …, 90%, 95%), for fractions uniform on [0,1], where *K* = 6*u*(1 − *u*), and for large urn groups with *ρ* = 0.1 and *x* = 0.5, where *K* is a beta density, the continuous counterpart of Stancu’s weights. The benefit is *b* = ∫ *ϕ*′*K du* − *c*.

### S6. History

Eggenberger and Pólya introduced their urn in 1923 to model contagion. Stancu used it in 1968, the year of Karlin’s *Total Positivity*, to generalise Bernstein’s operator. The same urn later became a standard model of relatedness in groups.

### S7. Proofs

Write *x*^(*k*)^ = *x*(*x* + *c*) … (*x* + (*k* − 1)*c*), with *x*^(0)^ = 1, and

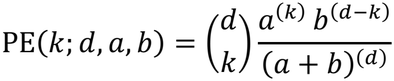

for the probability of *k* individuals of the first type in *d* draws from the urn.

#### A.1 Theorem 2

1. Given that the focal individual is a cooperator, its partners are *N* further draws from an urn that now holds *a* + *c* cooperators and *b* defectors, so *K*_*A*_ has the law PE(·; *N, a* + *c, b*). Likewise *K*_*B*_ has the law PE(·; *N, a, b* + *c*).
2. The urn law depends only on the ratios *a*/*c* and *b*/*c*. With *α* = *c*/(*a*′ + *b*′) and 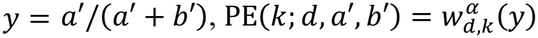.
3. For *K*_*A*_: *α* = *c*/(*s* + *c*) = *ρ* and *y* = (*a* + *c*)/(*s* + *c*) = *ρ* + (1 − *ρ*)*x*. For *K*_*B*_: *α* = *ρ* and *y* = *a*/(*s* + *c*) = (1 − *ρ*)*x*. ∎

#### A.2 Theorem 1

1. **Marginal benefits**. Writing *v*(*j*) = *v*(0) + ∑_*m*≥1_ *Δ v*_*m*−1_ **1**{*j* ≥ *m*} gives

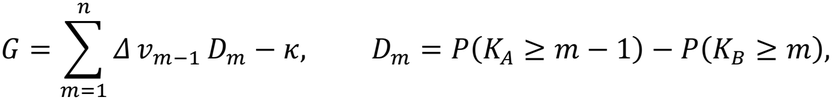

because a focal cooperator is in a group with *K*_*A*_ + 1 cooperators and a focal defector in a group with *K*_*B*_, so *G* = E[*v*(*K*_*A*_ + 1)] − E[*v*(*K*_*B*_)] − *κ*, and **1**{*K*_*A*_ + 1 ≥ *m*} = **1**{*K*_*A*_ ≥ *m* − 1}.
2. **Exchangeability**. Let *T* be the number of cooperators in the whole group, with law PE(·; *N* + 1, *a, b*). Given *T* = *t*, the focal individual is a cooperator with probability *t*/(*N* + 1). Hence

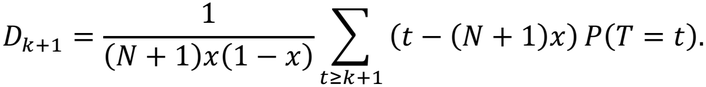
3. **Telescoping**. Let 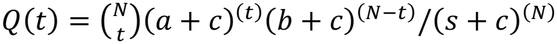, with *Q*(−1) = *Q*(*N* + 1) = 0. Using *a*(*a* + *c*)^(*t*−1)^ = *a*^(*t*)^, *b*(*b* + *c*)^(*N*−*t*)^ = *b*^(*N*+1−*t*)^ and *s*(*s* + *c*)^(*N*)^ = *s*^(*N*+1)^, direct substitution gives

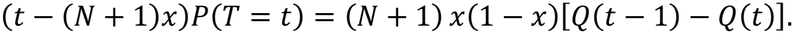

Summing over *t* ≥ *k* + 1 gives *D*_*k* +1_ = *Q*(*k*).
4. **Normalisation**. *Q*(*k*) differs from PE(*k*; *N, a* + *c, b* + *c*) only in the denominator, and

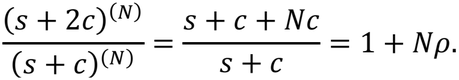

So *D*_*k*+1_ = [1 + (*n* − 1)ρ]PE(*k*; *N, a* + *c, b* + *c*).
5. **Stancu form**. By step 2 of A.1, 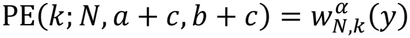 with *α* = *c*/(*s* + 2*c*) = ρ/(1 + ρ) and *y* = (*a* + *c*)/(*s* + 2*c*) = (ρ + (1 − ρ)*x*)/(1 + ρ). ∎

The proof uses only exchangeability and the product form of the urn law, so it holds for every *c* for which the urn is defined, including *c* = −1.

#### A.3 Factorial moments

For the urn with *a*′ and *b*′, 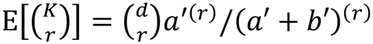, the probability that *r* given draws are all of the first type times the number of ways to choose them. In Stancu’s parametrisation this is 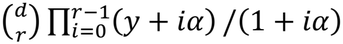. Since 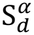 is linear, applying it to the binomial expansion of *Δv* gives the closed form of Section S3, and *r* = 1 gives the quadratic case, 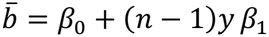. ∎

#### A.4 Theorem 3 and Proposition 2

1. **Equal coefficients**. The types *g*_1_, …, *g*_*n*_ of the members of a group are exchangeable, and *v*(*J*) is symmetric in them. For *ρ* < 1 their covariance matrix is non-singular, so the least-squares prediction of *v*(*J*) from them is unique, and it is unchanged by permuting them. All its coefficients are therefore equal, to some *β*, and *β* = Cov[*v*(*J*), *J*]/Var(*J*). The regression of *v*(*J*) on the actor’s type *g* and on its partners’ mean type *g*′ lies in the same span, so it has coefficient *β* on *g* and (*n* − 1)*β* on *g*′. Since *w* = *v*(*J*) − *κg, c* = *κ* − *β* and *b* = (*n* − 1)*β*.
2. **Relatedness**. By A.1, *r* = E[*g*′ ∣ *g* = 1] − E[*g*′ ∣ *g* = 0] = (*ρ* + (1 − ρ)*x*) − (1 − *ρ*)*x* = *ρ*.
3. **Price**. Because *g* is binary, Cov(*w, g*)/Var(*g*) = E[*w* ∣ *g* = 1] − E[*w* ∣ *g* = 0] = *G*. By least squares the same quantity is −*c* + *rb*. Hence *G* = [1 + (*n* − 1)*ρ*]*β* − *κ*, and Theorem 1 gives 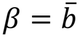.
4. **Multilevel form**. With *p* = *J*/*n*, Var(*J*) = *nx*(1 − *x*)[1 + (*n* − 1)*ρ*] and E[*J*(*n* − *J*)] = *n*(*n* − 1)*x*(1 − *x*)(1 − *ρ*). Group fitness is *v*(*J*) − *κp*, whose slope on *p* is *nβ* − *κ*, and Var(*p*)/E[*p*(1 − *p*)] = [1 + (*n* − 1)*ρ*]/[(*n* − 1)(1 − *ρ*)]. ∎
5. **Weights**. Write *v*(*J*) = *v*(0) + ∑_*k*_ Δ *v*_*k*_ **1**{*J* > *k*}. Then Cov[*v*(*J*), *J*] = ∑_*k*_ Δ *v*_*k*_ Cov(**1**{*J* > *k*}, *J*), so *β* = ∑_*k*_ *K*_*k*_ *Δv*_*k*_. Each covariance is non-negative because **1**{*J* > *k*} is non-decreasing in *J*, and ∑_*k*_ **1** {*J* > *k*} = *J* gives ∑_*k*_ *K*_*k*_ = 1 (Yitzhaki 1996).∎

Steps 1 to 5 hold for any exchangeable group structure, with *r* = *ρ* the correlation between the types of two members (in step 2, E[*g*′ ∣ *g* = 1] − E[*g*′ ∣ *g* = 0] equals that correlation for exchangeable binary types). This proves Proposition 2. Only the identification 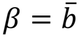 in step 3 uses the urn.

#### A.5 Proposition 1

1. **Product form**. By steps 3 and 4 of A.2, for every urn

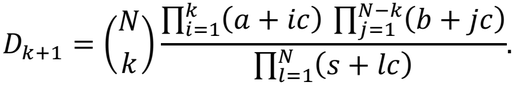

With *u* = *c*/*s, a* = *xs* and *b* = (1 − *x*)*s*,

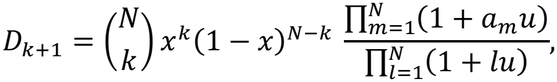

where (*a*_*m*_) is the list 1/*x*, 2/*x*, …, *k*/*x*, 1/(1 − *x*), …, (*N* − *k*)/(1 − *x*). Relatedness is *ρ* = *c*/(*s* + *c*) = *u*/(1 + *u*), which increases with *u*. A finite population of *Z* has *u* = −1/*Z*, random groups *u* = 0, and groups of relatives *u* > 0. Where every factor is positive, *D*_*k*+1_ > 0. In a finite population with *J* ≤ *k* or *Z* − *J* ≤ *N* − *k*, a factor vanishes and *D*_*k*+1_ = 0.
2. **Derivative**. Where every factor is positive, 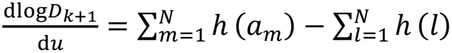, with *h*(*t*) = *t*/(1 + *tu*), which is increasing in *t* wherever 1 + *tu* > 0.
3. **Counting**. For each *l*, the number of *a*_*m*_ below *l* is at most (⌈*lx*⌉ − 1) + (⌈*l*(1 − *x*)⌉ − 1) ≤ *l* − 1, because ⌈*lx*⌉ + ⌈*l* − *lx*⌉ ≤ *l* + 1. So the *l*-th smallest *a*_*m*_ is at least *l*, and ∑_*m*_ *h* (*a*_*m*_) ≥ ∑_*l*_ *h* (*l*). The derivative is non-negative.
4. **Conclusion**. *D*_*k*+1_ is non-decreasing in *u*, and therefore in *ρ*: along finite populations as *Z* grows (where it is first zero and then positive and increasing), through *ρ* = 0, where it is the binomial weight 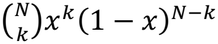, and through all *ρ* > 0. ∎

The argument was checked numerically on 4,000 random cases with *N* ≤ 24 across negative and positive *u*, with no exception (Table S1).

#### A.6 Propositions 3 and 4

1. **Hoppe’s urn**. With *a* + *b* = *s* and *c* added per draw, the (*i* + 1)-th draw copies the type of one of the *i* earlier draws, chosen uniformly, with probability *ic*/(*s* + *ic*) = *i*/(*θ* + *i*), *θ* = *s*/*c* = (1 − *ρ*)/*ρ*, and is otherwise a fresh draw from the original composition. This is Hoppe’s (1984) urn, so the partition of *ℓ* draws into origins follows the Ewens formula. Fresh draws are independent cooperators with probability *x*.
2. **Associations**. *r*_*ℓ*_ = ∑_*m*_ *u*_*ℓ*→*m*_ *x*^*m*^ = (*θx*)^(*ℓ*)^/*θ*^(*ℓ*)^, by ∑_*m*_ |*s*(ℓ, *m*)| *z*^*m*^ = *z*^(*ℓ*)^, which is ∏_*i*<*ℓ*_ (*x* + *i*α′) /(1 + *i*α′) with α′ = 1/*θ*. Ohtsuki’s equation (2.4) is *x*(1 − *x*) times the gradient of the structure whose associations are *r*_*ℓ*_; with the urn’s *r*_*ℓ*_ that gradient is the one of Theorem 2 (checked numerically, Table S1).
3. **Quadratic benefits**. For *Δv*_*k*_ = *β*_0_ + *β*_1_*k, G* depends on the structure only through *r*_1_ =*x, r*_2_ = *ρx* + (1 − *ρ*)*x*^2^ and *r*_3_ = *P*_3_*x* + 3(*ρ* − *P*_3_)*x*^2^ + (1 − 3*ρ* + 2*P*_3_)*x*^3^, the last because three members have one, two or three origins with probabilities *P*_3_, 3(*ρ* − *P*_3_) and 1 − 3*ρ* + 2*P*_3_ (Ohtsuki 2014). Writing *G* through the conditional moments of *K*_*A*_ and 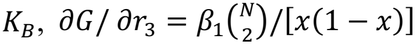 and ∂*r*_3_/ ∂*P*_3_ = *x*(1 − *x*)(1 − 2*x*), and *G* is linear in *P*_3_. The urn has *P*_3_ = *u*_3→1_ = 2*ρ*^2^/(1 + *ρ*). ∎
4. **Shortcut**. Stancu’s second factorial moment with parameter *ρ* exceeds the binomial one by 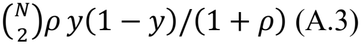; Theorem 2 then gives the difference. ∎

#### A.7 Lemmas on sign changes

##### Lemma A1 (positive relatedness).

For *α* = *ρ*/(1 + *ρ*) > 0, the kernel 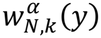 is totally positive in (*y, k*) (also shown, for beta-binomial weights, by Archetti 2026). Hence the number of sign changes of 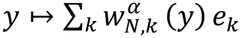 on (0,1) is at most the number of sign changes of the sequence (*e*_*k*_).

*Proof*. The urn law is a beta mixture of binomials:

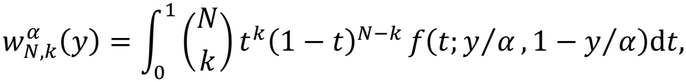

with *f* the beta density. The binomial factor equals 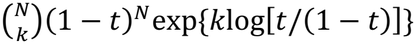, and the beta density equals *t*^−1^(1 − *t*)^1/*α*−1^exp{(*y*/*α*)log[*t*/(1 − *t*)]}/*B*(*y*/*α*, (1 − *y*)/*α*). Both are exponential kernels in an increasing function of *t*, times positive factors, and so are totally positive. Their composition is totally positive (Karlin 1968, the basic composition formula), and total positivity implies the variation-diminishing property (Karlin 1968). ∎

##### Lemma A2 (finite populations).

For *d* ≤ *M*, the matrix with entries *H*(*i*; *M, J, d*), the probability of *i* cooperators in *d* draws without replacement from *M* individuals of which *J* are cooperators, with rows *J* and columns *i*, is totally non-negative. Hence the number of sign changes of *J* ↦ ∑_*i*_ *H* (*i*; *M, J, d*) *e*_*i*_ is at most that of (*e*_*i*_).

*Proof*.

1. By the symmetry of the hypergeometric distribution, 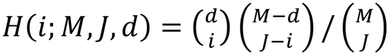.
2. The matrix of the middle factor is the Toeplitz matrix of the coefficients of (1 + *z*)^*M*−*d*^. It is a product of *M* − *d* bidiagonal matrices, each totally non-negative, so by the Cauchy–Binet formula it is totally non-negative.
3. Multiplying rows and columns by positive numbers preserves the sign of every minor.
4. Total non-negativity implies the variation-diminishing property (Karlin 1968). ∎

In a finite population the weights of Theorem 1 at *J* cooperators are *H*(*i*; *Z* − 2, *J* − 1, *n* − 1), times the positive factor (*Z* − *n*)/(*Z* − 1), so Lemma A2 applies with *M* = *Z* − 2 and *d* = *n* − 1 ≤ *Z* − 2.

### S8. Numerical checks (Table S1)

| Result | Check | Largest error |
|---|---|---|
| Telescoping identity (A.2, step 3) | 2,000 random cases, *c* ≥ 0 including *c* = 0, *N* ≤ 15 | 2.4 × 10<sup>−15</sup> |
| Theorem 2 | 1,500 random games, half beta-binomial and half finite populations (*Z* < 60, *n* ≤ 13) | 1.1 × 10<sup>−14</sup> |
| Theorem 1 | the same 1,500 cases, random benefit functions | 7.1 × 10<sup>−15</sup> |
| Urn laws against library beta-binomial and hypergeometric probabilities | 300 cases each | 3.6 × 10<sup>−15</sup> |
| Factorial moments (A.3) | 1,000 random cases, *d* ≤ 14 | 6.8 × 10<sup>−13</sup> |
| Quadratic closed form | 500 random cases, *n* ≤ 14 | 8.5 × 10<sup>−14</sup> |
| Weights at *ρ* = −1/(*Z* − 1) below those at *ρ* = 0, at *x* = *J*/*Z* | 68,555 cases, *Z* ≤ 79, *n* ≤ 24 | no exception |
| Proposition 1: finite-population weights non-decreasing in *Z* at fixed *x*, and below binomial | 17,448 population sizes, *n* ≤ 20, *Z* < 400, ten frequencies | no exception |
| Proposition 1: product form non-decreasing in *u* = *c*/*s*, negative and positive | 4,000 random cases, *N* ≤ 24 | no exception |
| Proposition 2: *G* = [1 + (*n* − 1)*ρ*] ∑<sub>*k*</sub> *K*<sub>*k*</sub> *Δv*<sub>*k*</sub> − *κ* | 2,000 random founder groups and clonal mixtures, *n* ≤ 15 | 1.3 × 10<sup>−14</sup>; all *K*<sub>*k*</sub> ≥ 0 |
| Proposition 3: Ewens associations equal Stancu moments | 300 random cases, *n* ≤ 9 | 7.8 × 10<sup>−16</sup> |
| Proposition 3: Ohtsuki’s equation (2.4) equals *x*(1 − *x*)*G* | the same 300 cases, random games | 2.1 × 10<sup>−13</sup> |
| Proposition 4: quadratic error, founder groups and clonal mixtures | 2,000 random cases | 2.4 × 10<sup>−13</sup> |
| Shortcut error for quadratic benefits | the same 2,000 cases | 1.2 × 10<sup>−13</sup> |
| Large groups: *nb̄* tends to the beta-weighted mean slope | logistic *ϕ*, *x* = 0.5, *ρ* = 1/3: 1.290, 1.303 at *n* = 50, 200; limit 1.308 | converges |
| Uniform fractions: regression slope equals ∫ 6*u*(1 − *u*)*ϕ*′(*u*) d*u* | logistic *ϕ* | equal to six digits |
| Theorem 3, regression terms | 3,000 random cases, 70% urn groups and 30% finite populations | 1.6 × 10<sup>−13</sup> |
| *b̄* as the slope Cov[*v*(*J*), *J*]/Var(*J*) | 3,000 random cases | 4.1 × 10<sup>−15</sup> |
| Multilevel slope and relatedness | the same 3,000 cases | 4.3 × 10<sup>−14</sup> |
| Clonal limit | *n* = 8, *x* = 0.3: *G* = 3.857, 4.190, 4.223 at *ρ* = 0.9, 0.99, 0.999; limit 4.227 | converges |

### S9. Simulated experiments and data (Tables S2 and S3)

**Table S2.** Wrong direction of selection in simulated experiments (% of 3,000 cases). Each experiment measured *M* groups of 10 with noise of standard deviation *σ* on individual fitness; see main text, *Materials and Methods*.

| *M* | *σ* | Target population | Benefit curve | Regression *b*, *c* | Regression *b*, *c* without noise |
|---|---|---|---|---|---|
| 200 | 0.1 | finite population (*Z* = 50) | 1.3 | 10.3 | 10.3 |
| 200 | 0.1 | founder groups | 1.9 | 7.8 | 7.1 |
| 200 | 0.1 | urn, new *ρ* and *x* | 3.9 | 18.4 | 18.2 |
| 200 | 0.1 | urn, new *ρ* | 2.0 | 7.7 | 7.2 |
| 50 | 0.2 | finite population (*Z* = 50) | 5.3 | 12.1 | 10.3 |
| 50 | 0.2 | founder groups | 4.3 | 7.9 | 6.3 |
| 50 | 0.2 | urn, new *ρ* and *x* | 8.0 | 20.1 | 19.2 |
| 50 | 0.2 | urn, new *ρ* | 5.3 | 9.0 | 7.1 |

**Table S3.** Change in global producer fraction after Poisson dilution (Chuang et al. 2009): observed and predicted from the fixed-fraction experiment. Intervals are 2.5–97.5% of 500 bootstrap resamples of the 21 trials.

| Treatment of end bins | *λ* | Observed (288 wells) | Benefit curve | Fixed *b* and *c* |
|---|---|---|---|---|
| bin centres | 2.4 | 0.271 | 0.189 (0.185, 0.192) | 0.184 (0.179, 0.188) |
| bin centres | 4.8 | 0.140 | 0.088 (0.086, 0.091) | 0.077 (0.074, 0.081) |
| bin centres | 9.6 | 0.045 | 0.020 (0.018, 0.022) | 0.002 (-0.002, 0.006) |
| bin centres | 19.2 | -0.002 | -0.011 (-0.014, -0.009) | -0.030 (-0.034, -0.027) |
| bin centres | 200 | -0.028 | -0.037 (-0.039, -0.034) | -0.054 (-0.058, -0.051) |
| end bins at 0 and 1 | 2.4 | 0.271 | 0.208 (0.203, 0.211) | 0.203 (0.198, 0.208) |
| end bins at 0 and 1 | 4.8 | 0.140 | 0.095 (0.093, 0.098) | 0.085 (0.081, 0.088) |
| end bins at 0 and 1 | 9.6 | 0.045 | 0.021 (0.018, 0.023) | 0.002 (-0.001, 0.006) |
| end bins at 0 and 1 | 19.2 | -0.002 | -0.011 (-0.014, -0.009) | -0.030 (-0.034, -0.027) |
| end bins at 0 and 1 | 200 | -0.028 | -0.037 (-0.039, -0.034) | -0.054 (-0.058, -0.051) |

## Notes

### Competing Interest Statement

The authors have declared no competing interest.

