## Supplementary material for "Hamilton’s rule for public goods": SI: extract_chuang_fig3A.py

```
"""Read the Poisson-dilution results of Chuang et al. (2009), Fig. 3A, from the
vector graphics of the published PDF (Science 323:272-275).

Usage:  python extract_chuang_fig3A.py path/to/Chuang2009.pdf [output_folder]
Writes: chuang2009_fig3A_observed.csv    change in global producer fraction:
                                         288-well pool and the three 96-well pools
        chuang2009_fig3A_histograms.csv  initial producer fractions (20 bins of 5%),
                                         normalised to sum to 1 for each Poisson mean
Requires: pdfplumber, numpy, pandas. The coordinates below are those of page 4 of
the publisher's PDF; another copy of the article may differ.
"""
import os
import sys

import numpy as np
import pandas as pd
import pdfplumber

pdf_path = sys.argv[1]
out = sys.argv[2] if len(sys.argv) > 2 else "."
os.makedirs(out, exist_ok=True)

pg = pdfplumber.open(pdf_path).pages[3]
y0, ym = 193.45, 217.16                 # axis calibration: y of 0 and of -0.05
sc = 0.05 / (ym - y0)
val = lambda y: -(y - y0) * sc
lams = [2.4, 4.8, 9.6, 19.2, 200.0]

# grey bars: 288-well pool, in order of Poisson mean
bars = [r for r in pg.rects if r["x0"] < 300 and r.get("non_stroking_color") == (0.0, 0.0, 0.0, 0.25)
        and r["x1"] - r["x0"] > 10]
bars = sorted({(round(r["x0"], 1), round(r["top"], 2), round(r["bottom"], 2)) for r in bars})
obs = {lam: (val(top) if top < y0 - 0.01 else val(bot)) for (x0, top, bot), lam in zip(bars, lams)}

# small circles: the three 96-well pools, assigned to the nearest bar
circ = [c for c in pg.curves if c["x0"] > 80 and c["x1"] < 290 and 50 < c["top"] < 215 and 3 < c["x1"] - c["x0"] < 6]
cx = sorted({(round((c["x0"] + c["x1"]) / 2, 1), round((c["top"] + c["bottom"]) / 2, 2)) for c in circ})
centres = [x0 + 6 for (x0, _, _) in bars]
pools = {lam: [] for lam in lams}
for x, y in cx:
    pools[lams[int(np.argmin([abs(x - c) for c in centres]))]].append(val(y))
# a circle that is not a data point (e.g. a legend symbol) can be assigned to a bar:
# keep the three values closest to the 288-well value
pools = {lam: sorted(v, key=lambda q: abs(q - obs[lam]))[:3] for lam, v in pools.items()}

# histograms of initial producer fractions
hx = [(95.56, 124.4), (131.64, 160.48), (167.65, 196.56), (203.73, 232.57), (239.81, 268.65)]
base = 257.89
hr = [r for r in pg.rects if r.get("non_stroking_color") == (0.0, 0.0, 0.0, 0.34)]
hist = {}
for (a, b), lam in zip(hx, lams):
    h = np.zeros(20)
    for r in hr:
        if r["x0"] >= a - 0.2 and r["x1"] <= b + 0.2:
            k = min(int(round((r["x0"] - a) / ((b - a) / 20))), 19)
            h[k] = max(h[k], base - r["top"])
    hist[lam] = h / h.sum()

pd.DataFrame({"lambda": lams, "dp_288": [obs[l] for l in lams],
              "dp_96_pools": [";".join(f"{v:.4f}" for v in sorted(pools[l], reverse=True)) for l in lams]}
             ).to_csv(os.path.join(out, "chuang2009_fig3A_observed.csv"), index=False)
pd.DataFrame(hist, index=[f"{5 * i}-{5 * i + 5}%" for i in range(20)]).to_csv(
    os.path.join(out, "chuang2009_fig3A_histograms.csv"))
print(pd.read_csv(os.path.join(out, "chuang2009_fig3A_observed.csv")).to_string())
```
