## Supplementary material for "Hamilton’s rule for public goods": SI: predict_chuang.py

```
"""Prediction of the Poisson-dilution experiment of Chuang et al. (2009) from
their fixed-fraction experiment (main text Fig. 3C; SI Appendix, Table S3).

Usage:  python predict_chuang.py [data_folder] [output_folder]
Reads:  chuang2009_fig2A_digitized.csv   subpopulations of their Fig. 2A
        chuang2009_fig3A_histograms.csv  initial producer fractions, their Fig. 3A
        chuang2009_fig3A_observed.csv    observed change in global producer fraction
Writes: chuang2009_prediction.csv
Requires: numpy, pandas. Seeded bootstrap (500 resamples of the 21 trials).
"""
import os
import sys

import numpy as np
import pandas as pd

data = sys.argv[1] if len(sys.argv) > 1 else "../data"
out = sys.argv[2] if len(sys.argv) > 2 else "."
os.makedirs(out, exist_ok=True)

d = pd.read_csv(os.path.join(data, "chuang2009_fig2A_digitized.csv"))
obs = pd.read_csv(os.path.join(data, "chuang2009_fig3A_observed.csv"))
H = pd.read_csv(os.path.join(data, "chuang2009_fig3A_histograms.csv"), index_col=0)
H.columns = [float(c) for c in H.columns]

lams = [2.4, 4.8, 9.6, 19.2, 200.0]
centres = np.arange(20) * 0.05 + 0.025               # histogram bins of 5%
edges = [-0.02, 0.04, 0.12, 0.2, 0.29, 0.38, 0.47, 0.57, 0.68, 0.8, 0.9, 0.97, 1.02]  # 12 design fractions


def design_means(dd):
    """Mean growth w and mean change dp at each of the 12 fixed fractions."""
    g = dd.groupby(pd.cut(dd.p, edges), observed=True).agg(p=("p", "mean"), w=("w", "mean"), dp=("dp", "mean"))
    g.iloc[0, :] = [0.0, g.iloc[0].w, 0.0]           # pure groups: no change
    g.iloc[-1, :] = [1.0, g.iloc[-1].w, 0.0]
    return g


def predict_curve(g, pp, prob):
    """Global change E[w(p)(p + dp(p))]/E[w(p)] - E[p], from the benefit curves."""
    w = np.interp(pp, g.p, g.w)
    dp = np.interp(pp, g.p, g.dp)
    return (prob * w * (pp + dp)).sum() / (prob * w).sum() - (prob * pp).sum()


def fit_linear(dd):
    """Multilevel linear model of Chuang et al. (2010): growth a + b p, within-group cost c."""
    a, b = np.polyfit(dd.p, dd.w, 1)[::-1]
    x = dd.p * (1 - dd.p)
    y = -(dd.w * dd.dp)
    c = (x * y).sum() / (x * x).sum()
    return a, b, c


def predict_linear(abc, pp, prob):
    a, b, c = abc
    w = a + b * pp
    return (prob * (w * pp - c * pp * (1 - pp))).sum() / (prob * w).sum() - (prob * pp).sum()


def hr_terms(pp, prob):
    m = (prob * pp).sum()
    return (prob * (pp - m) ** 2).sum() / (prob * pp * (1 - pp)).sum()


g = design_means(d)
abc = fit_linear(d)
cols = d.color.unique()
byc = {c: d[d.color == c] for c in cols}
rows = []
for variant in ["bin centres", "end bins at 0 and 1"]:
    pp = centres.copy()
    if variant != "bin centres":
        pp[0], pp[-1] = 0.0, 1.0
    rng = np.random.default_rng(7)
    bsets = []
    for _ in range(500):                            # resample trials (colours)
        s = pd.concat([byc[c] for c in rng.choice(cols, len(cols))])
        bsets.append((design_means(s), fit_linear(s)))
    for lam in lams:
        prob = H[lam].values
        pc = predict_curve(g, pp, prob)
        pl = predict_linear(abc, pp, prob)
        bs = np.array([(predict_curve(gg, pp, prob), predict_linear(ab, pp, prob)) for gg, ab in bsets])
        r = hr_terms(pp, prob)
        a, b, c = abc
        rows.append(dict(variant=variant, lam=lam,
                         observed=obs.set_index("lambda").loc[lam, "dp_288"],
                         curve=pc, curve_lo=np.percentile(bs[:, 0], 2.5), curve_hi=np.percentile(bs[:, 0], 97.5),
                         fixed_bc=pl, fixed_lo=np.percentile(bs[:, 1], 2.5), fixed_hi=np.percentile(bs[:, 1], 97.5),
                         r=r, rb_minus_c=r * b - c, mean_p0=(prob * pp).sum()))

res = pd.DataFrame(rows)
res.to_csv(os.path.join(out, "chuang2009_prediction.csv"), index=False)
pd.set_option("display.width", 220)
print(res.round(4).to_string())
e = res[res.variant == "end bins at 0 and 1"]
print("RMSE curve %.3f, fixed b and c %.3f" % (np.sqrt(((e.curve - e.observed) ** 2).mean()),
                                               np.sqrt(((e.fixed_bc - e.observed) ** 2).mean())))
```
