## Supplementary material for "Hamilton’s rule for public goods": SI: simulate_prediction.py

```
"""Simulated experiments (main text Fig. 2D; SI Appendix, Table S2).

For 3,000 random logistic benefits, an experiment measures M groups of n = 10
in one urn population, with Gaussian noise on individual fitness. From it we
estimate either regression b and c or the benefit curve v(j) and cost kappa,
and predict the direction of selection in four other populations.

Usage:  python simulate_prediction.py [output_folder]
Writes: prediction_sim.csv (one row per case, experiment and target population)
        prediction_summary.csv (percentages of wrong predictions, Table S2)
Requires: numpy, scipy, pandas. Seeded; runs in a few minutes.
"""
import os
import sys
from math import comb

import numpy as np
import pandas as pd
from scipy.stats import binom, betabinom, hypergeom

out = sys.argv[1] if len(sys.argv) > 1 else "."
os.makedirs(out, exist_ok=True)

rng = np.random.default_rng(2026)
n = 10
N = n - 1
jj = np.arange(n + 1)


def PJ_urn(x, rho):
    """Distribution of the number of cooperators in an urn (beta-binomial) group."""
    if rho <= 1e-12:
        return binom.pmf(jj, n, x)
    t = (1 - rho) / rho
    return betabinom.pmf(jj, n, x * t, (1 - x) * t)


def PJ_founder(x, f):
    """Groups founded by f founders drawn at random."""
    P = np.zeros(n + 1)
    for j in range(f + 1):
        P += binom.pmf(j, f, x) * binom.pmf(jj, n, j / f)
    return P


def PJ_finite(Z, J):
    """Groups drawn without replacement from a population of Z with J cooperators."""
    return hypergeom.pmf(jj, Z, J, n)


def weights(PJ):
    """Proposition 2: weights K_k and relatedness rho from the composition distribution."""
    m = jj @ PJ
    var = ((jj - m) ** 2) @ PJ
    x = m / n
    rho = (var / (n * x * (1 - x)) - 1) / (n - 1)
    K = np.array([((jj > k) * (jj - m)) @ PJ / var for k in range(n)])
    return K, rho


def G_of(dv, kap, PJ):
    """Gradient [1 + (n-1) rho] * sum_k K_k dv_k - kappa (Result 1)."""
    K, rho = weights(PJ)
    return (1 + N * rho) * (K @ dv) - kap, rho


def logistic_v(s, h):
    f = lambda u: 1 / (1 + np.exp(-s * (u - h)))
    return (f(jj / n) - f(0)) / (f(1) - f(0))


def experiment(v, kap, PJ, M, sig):
    """Measure M groups; return regression b, c and the estimated curve and cost."""
    J = rng.choice(n + 1, size=M, p=PJ / PJ.sum())
    g = np.concatenate([np.r_[np.ones(j), np.zeros(n - j)] for j in J])
    Jg = np.repeat(J, n)
    w = v[Jg] - kap * g + rng.normal(0, sig, size=g.size)
    gp = (Jg - g) / (n - 1)                         # partners' mean type
    X = np.c_[np.ones_like(g), g, gp]
    co = np.linalg.lstsq(X, w, rcond=None)[0]
    b_reg, c_reg = co[2], -co[1]
    obs = np.unique(Jg)                             # one indicator per observed composition
    D = (Jg[:, None] == obs[None, :]).astype(float)
    co2 = np.linalg.lstsq(np.c_[D, g], w, rcond=None)[0]
    vhat = np.interp(jj, obs, co2[:-1])             # linear interpolation, flat beyond range
    return b_reg, c_reg, np.diff(vhat), -co2[-1]


rows = []
for case in range(3000):
    s = rng.uniform(3, 30)
    h = rng.uniform(0.1, 0.9)
    kap = rng.uniform(0.005, 0.3)
    v = logistic_v(s, h)
    dv = np.diff(v)
    x1 = rng.uniform(0.1, 0.9)
    rho1 = rng.uniform(0, 0.5)
    P1 = PJ_urn(x1, rho1)
    K1, _ = weights(P1)
    beta1 = K1 @ dv
    b_true, c_true = N * beta1, kap - beta1          # Result 4, without noise
    for M, sig in [(200, 0.1), (50, 0.2)]:
        b_reg, c_reg, dvh, kh = experiment(v, kap, P1, M, sig)
        targets = {}
        targets["urn, same x"] = PJ_urn(x1, rng.uniform(0, 0.5))
        x2 = rng.uniform(0.1, 0.9)
        targets["urn, new x"] = PJ_urn(x2, rng.uniform(0, 0.5))
        targets["founder groups"] = PJ_founder(x1, int(rng.integers(2, 11)))
        Z = 50
        targets["finite population"] = PJ_finite(Z, int(round(x1 * Z)))
        for tname, P2 in targets.items():
            Gex, r2 = G_of(dv, kap, P2)
            if tname == "finite population":
                r2 = -1 / (Z - 1)
            Gcurve, _ = G_of(dvh, kh, P2)
            rows.append(dict(case=case, M=M, sig=sig, target=tname, G_exact=Gex,
                             G_curve=Gcurve, G_reg=r2 * b_reg - c_reg,
                             G_reg_noiseless=r2 * b_true - c_true,
                             b_reg=b_reg, c_reg=c_reg, c_true=c_true, kap=kap))

df = pd.DataFrame(rows)
df.to_csv(os.path.join(out, "prediction_sim.csv"), index=False)


def summ(d):
    big = d[np.abs(d.G_exact) > 0.01]
    wrong = lambda a, b: 100 * (np.sign(a) != np.sign(b)).mean()
    return pd.Series({
        "n": len(d),
        "curve wrong %": wrong(d.G_curve, d.G_exact),
        "regression wrong %": wrong(d.G_reg, d.G_exact),
        "regression (noiseless) wrong %": wrong(d.G_reg_noiseless, d.G_exact),
        "curve wrong, |G|>0.01 %": wrong(big.G_curve, big.G_exact),
        "regression wrong, |G|>0.01 %": wrong(big.G_reg, big.G_exact),
        "curve MAE": np.abs(d.G_curve - d.G_exact).mean(),
        "regression MAE": np.abs(d.G_reg - d.G_exact).mean()})


tab = df.groupby(["M", "sig", "target"]).apply(summ).round(3)
tab.to_csv(os.path.join(out, "prediction_summary.csv"))
print(tab.to_string())
```
