## Supplementary material for "Hamilton’s rule for public goods": SI: README.md

# Dataset S1 for "Hamilton's rule for public goods"

Digitised data, simulation output and code for the simulated experiments (main text Fig. 2D; SI Appendix, Table S2) and the test with the data of Chuang, Rivoire & Leibler (2009) (main text Fig. 3; SI Appendix, Table S3).

## data/

The data were read from the vector graphics of the published PDF of Chuang JS, Rivoire O, Leibler S (2009) Simpson's paradox in a synthetic microbial system. Science 323:272–275, doi:10.1126/science.1166739. The coordinates of the plotted markers were calibrated against the axis ticks; the values were not read off an image.

| File | Contents |
|---|---|
| `chuang2009_fig2A_digitized.csv` | Their Fig. 2A, one row per subpopulation (228 of 252; identical overlapping markers cannot be separated). `p`: initial producer fraction; `w`: normalised growth (top panel); `dp`: change in producer fraction (bottom panel, matched by trial colour and position; the two panels agree to within 0.006); `color`: the trial's marker colour (RGBA), which identifies the 21 trials. |
| `chuang2009_fig3A_observed.csv` | Their Fig. 3A: change in the global producer fraction after groups founded by Poisson dilution (mean `lambda` founders) were grown and pooled. `dp_288`: the 288-well pool; `dp_96_pools`: the three 96-well pools, separated by semicolons. |
| `chuang2009_fig3A_histograms.csv` | Their Fig. 3A: distribution of initial producer fractions in 20 bins of 5%, one column per Poisson mean, normalised to sum to 1. |

## results/

| File | Contents |
|---|---|
| `prediction_sim.csv` | Simulated experiments: one row per benefit function (`case`, 3,000), experiment (`M` groups of 10, noise `sig`) and target population (`target`). `G_exact`: true gradient in the target; `G_curve`: predicted from the estimated benefit curve; `G_reg`: predicted from regression b and c (`b_reg`, `c_reg`); `G_reg_noiseless`: the same without measurement noise; `c_true`: the regression cost without noise (Result 4); `kap`: the true cost. |
| `prediction_summary.csv` | Percentage of wrong directions of selection, by experiment and target (Table S2), with mean absolute errors. |
| `chuang2009_prediction.csv` | Predicted and observed change in the global producer fraction at each Poisson mean (Table S3), for both treatments of the end bins (`variant`): from the benefit curves (`curve`) and from fixed b and c (`fixed_bc`), with 2.5% and 97.5% bootstrap limits over the 21 trials (`_lo`, `_hi`); `r`, `rb_minus_c` and `mean_p0` describe the founder distribution. |

## code/

Python 3 with numpy, scipy and pandas (pdfplumber for the extraction). Each script is seeded and reproduces the files in `results/` exactly.

| Script | Produces | Time |
|---|---|---|
| `simulate_prediction.py [out]` | `prediction_sim.csv`, `prediction_summary.csv` | ~20 s |
| `predict_chuang.py [data] [out]` | `chuang2009_prediction.csv`; prints the root-mean-square errors (0.037 for the curve, 0.047 for fixed b and c) | ~20 s |
| `extract_chuang_fig3A.py chuang2009.pdf [out]` | `chuang2009_fig3A_observed.csv`, `chuang2009_fig3A_histograms.csv`, from the publisher's PDF (not included) | seconds |

Example, from the `code` folder:

```
python simulate_prediction.py ../results
python predict_chuang.py ../data ../results
```
